# BCR Mutation Mediates Resistance to Asciminib in BCR::ABL1-positive Leukemia

**DOI:** 10.64898/2026.11.29.770061

**Authors:** Valentina Nardi, Joshua Schwieterman, Sekhu Ansari, Zachary Kincaid, Meenu Kesarwani, Mohammad Azhar, Tahira Yousuf, Noor Amir, Areeba Khan, Scott Ryall, Andrew M. Brunner, Maria de los Reyes Capilla-Guerra, Gabriel K. Griffin, Tahir Latif, Nicholas Nassar, George Q. Daley, Mohammad Azam

## Abstract

**BACKGROUND:** Resistance to single-agent tyrosine kinase inhibitors (TKIs) in chronic myeloid leukemia (CML) has prompted combination therapies targeting both the ATP-binding pocket and the allosteric myristoyl binding site of BCR::ABL1. We report a clinical case of resistance to combined ponatinib and asciminib in a CML patient with e13a2-BCR::ABL1 at diagnosis who relapsed with B-cell acute lymphoblastic leukemia harboring a novel e6a3 fusion and T315I mutation.

**METHODS:** We explored kinase activity in the e6a3 fusion and variants, and performed resistance screening using asciminib combined with an ATP-site inhibitor (nilotinib, ponatinib, dasatinib, or bosutinib), followed by sequencing, structural modeling, and biochemical drug-sensitivity assays.

**RESULTS:** Resistant clones emerged at comparable frequencies across drug combinations, except with bosutinib, which markedly suppressed resistance. Sequencing revealed mutations in BCR (DBL, PH, exons 13-14) and ABL1 (CAP, SH3, SH2, kinase domains), including deletions spanning BCR and ABL1 regulatory domains that disrupt interdomain autoinhibition. Hyperactivated variants resisted ponatinib, nilotinib, and asciminib alone or in combination, but remained sensitive to dasatinib and bosutinib, unless T315I was present. Combining axitinib, asciminib, and low-dose ponatinib fully suppressed BCR::ABL1^e6a3/T315I^ enzymatic activity. Clinically, we found additional TKI- or asciminib-resistant CML patients lacking kinase domain mutations who carried mutations in these same BCR regions, or the e6a3 variant.

**CONCLUSIONS:** Asciminib selects for hyperactivated kinases that disrupt BCR-regulated autoinhibition. Combining asciminib with bosutinib, or adding axitinib for gatekeeper variants warrants clinical evaluation. Diagnostic sequencing should expand beyond the ABL1 kinase domain to include BCR and ABL1 allosteric regions.

## Introduction

Tyrosine kinase inhibitor (TKI) therapy has transformed the treatment of chronic myeloid leukemia (CML)^1-5^, yet 20 to 30 percent of newly diagnosed patients develop intolerance or resistance^6,7^, and outcomes remain poor for CML blast crisis and Philadelphia chromosome-positive (Ph+) acute lymphoblastic leukemia (ALL)^8-10^. ABL1 kinase domain mutations can impair drug binding or activate the kinase, conferring resistance to inhibitors that target the inactive conformation (type II; e.g., imatinib, nilotinib, rebastinib, and ponatinib)^11-14^. Inhibitors targeting the active conformation (type I; dasatinib and bosutinib) suppress many activating mutations, but remain vulnerable to gatekeeper variants^15-18^.

Selective sequential TKI therapy is highly effective against single mutations but can select for BCR::ABL1 variants that harbor multiple, compound mutations^19-24^. Although compound mutations are not major drivers of resistance in chronic-phase CML^25^, they are more frequently observed in advanced-phase and heavily pretreated disease^26,27^. Combination therapy with asciminib, an allosteric inhibitor that Specifically Targets the ABL1 Myristoyl Pocket (STAMP)^28^, and ATP-site inhibitors has been shown to reduce the emergence of resistance^29,30^. Similarly, asciminib combined with ponatinib restores sensitivity to compound mutations that include the T315I gatekeeper mutation^31^. Preclinical and clinical findings have provided a rationale for evaluating asciminib in combination with ATP-competitive ABL1 inhibitors in completed (NCT02081378 and NCT03578367) and ongoing trials (NCT03595917, NCT03906292, NCT05143840, and NCT06368414), as well as with the CD19-directed bispecific antibody blinatumomab (NCT06308588) or chemotherapy (NCT07604233). Nevertheless, resistance to combination therapy remains a clinical challenge.

Here, we report resistance to ponatinib plus asciminib associated with a novel BCR::ABL1 e6a3 fusion harboring the gatekeeper mutation p.T315I. Biochemical studies and structural modeling suggest that BCR regulates the autoinhibited state of ABL1, and provide evidence that asciminib selects for hyperactivated kinases harboring mutations that disrupt BCR-mediated kinase autoinhibition. Asciminib, axitinib and low-dose ponatinib overcame BCR::ABL1^e6a3/T315I^-mediated resistance in murine and primary human cells *in vitro*. Finally, we found additional patients who developed resistance while undergoing treatment with asciminib who harbor similar BCR mutations or e6a3 fusions. These findings support sequencing the BCR region when investigating therapeutic resistance, evaluating axitinib against compound mutants harboring gatekeeper mutations, and exploring the combination of asciminib and bosutinib as upfront therapy.

## Methods

Material and methods are described in the supplementary methods.

## Results

### Patient clinical history

A 74-year-old patient with CML and a BCR::ABL1 e13a2 transcript achieved deep molecular response (DMR; ≥4–4.5-log reduction) after eight years of imatinib (**Fig. 1A**). After two further years of sustained response, treatment was stopped; the patient remained in treatment-free remission (TFR) for 2.5 years before molecular relapse. Dasatinib was replaced by imatinib because of gastrointestinal toxicity. Six months later, the patient developed biphenotypic blast crisis involving myeloid and B-lymphoid (B-ALL) lineages, with an e13a2 G250E P-loop mutation. The patient was treated with hydroxyurea followed by ponatinib plus prednisone, which produced a modest response with no additional mutation detected. Ponatinib plus asciminib then induced a rapid hematologic response and DMR within three months (**Fig. 1B**). Six months later, the patient relapsed with B-ALL, and was found to harbor a novel BCR exon 6–ABL1 exon 3 transcript (e6a3) which likely arose through internal deletion of the prior e13a2 allele, together with the T315I mutation (**Fig. 1C, Supplementary Fig. 1, Supplementary Table 1, and Supplementary Methods**).

**Figure 1.**
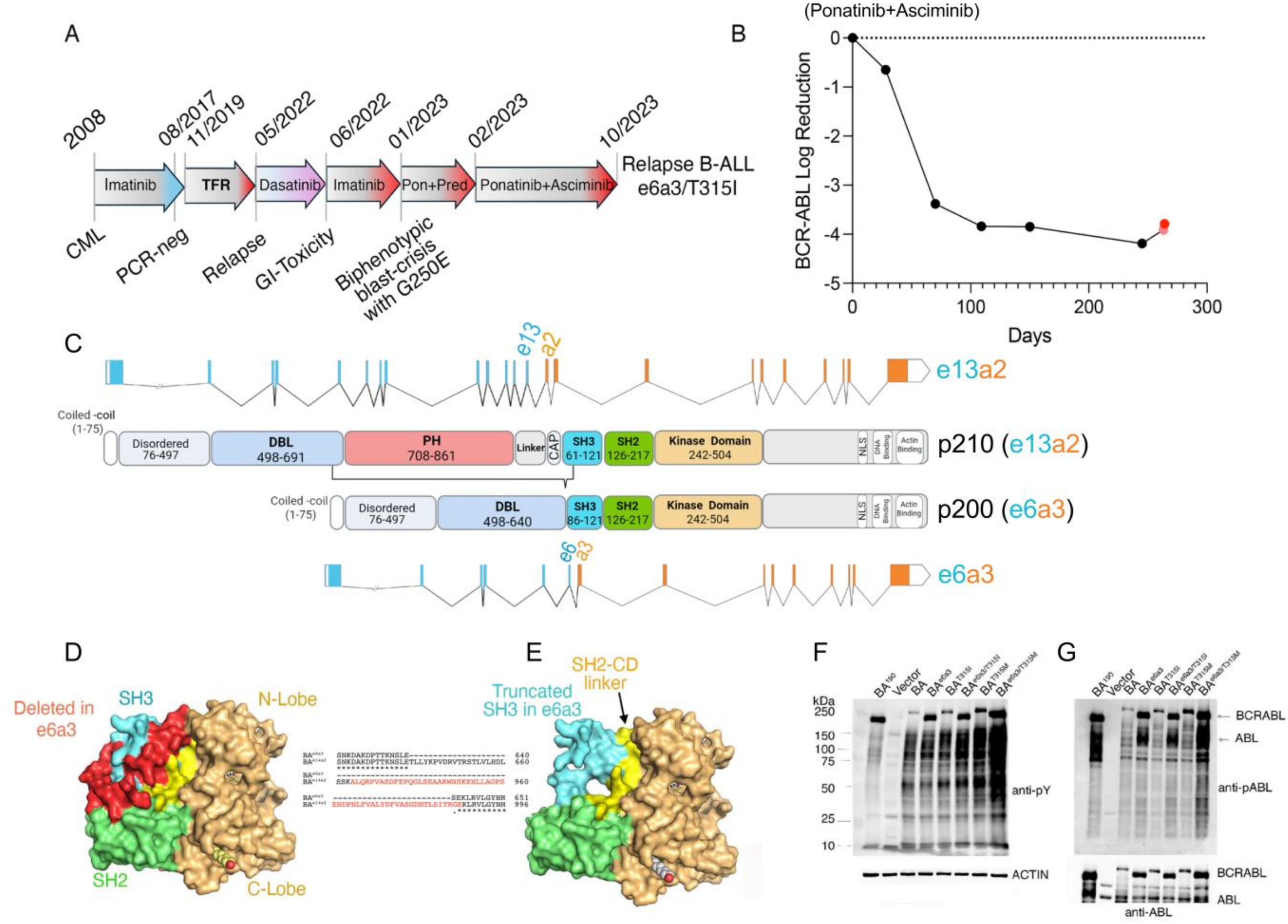
Clinical emergence of a hyperactivated BCR::ABL1 e6a3/T315I variant conferring resistance to combined ponatinib and asciminib therapy. **A**. Schematic timeline showing the clinical course of a patient with chronic myeloid leukemia (CML), including response to imatinib, achievement of treatment-free remission, progression to biphenotypic blast crisis, and subsequent relapse with B-ALL harboring BCR::ABL1 e6a3/T315I following combined ponatinib and asciminib treatment. **B**.Quantitative RT-PCR analysis showing BCR::ABL1 transcript levels during treatment with ponatinib plus asciminib. The patient achieved a deep molecular response within three months, with an approximately four-log reduction in BCR::ABL1 transcripts. The subsequent increase in transcript levels (red dot) indicates molecular relapse. **C**.Schematic representation of the BCR::ABL1-e13a2 (p210) and e6a3 (p200) fusion transcripts and their corresponding protein domain architecture. The e6a3 fusion joins BCR exon 6 directly to ABL1 exon 3, deleting BCR residues T641–E902, which include the C-terminal portion of the DBL domain, the entire PH domain, and exon 13. The fusion also removes ABL1 exon 2–encoded residues comprising the CAP (A28-S59, ABL1 numbering) region and part of the SH3 domain (E60-G85). **D–E**. Structural representations of the autoinhibited ABL1 kinase illustrating the consequences of deleting exon 2–encoded regulatory residues in BCR::ABL1^e6a3^. D. Surface representation of ABL1 showing the exon 2–encoded CAP and SH3 residues deleted in e6a3 (shown in red surface). The SH3, SH2, and kinase domains are shown in cyan, green, and tan, respectively. Aligned amino acid sequences of BA^e6a3^ and BA^e14a2^ are shown to highlight the fusion junctions. ABL1-derived amino acids deleted from the CAP and SH3 domains are indicated in red. E. Structural representation of the truncated SH3 domain in e6a3, highlighting the loss of exon 2–encoded residues and the altered SH3–SH2 regulatory arrangement. The sequence alignment indicates the fusion junction and deleted regulatory residues. **F–G**. Representative immunoblot analysis of total tyrosine phosphorylation and BCR::ABL1 autophosphorylation in HEK293T cells expressing BCR::ABL1 p210, p190, e6a3, and the indicated gatekeeper variants. F. Immunoblot showing total phosphotyrosine levels (anti-pY), with ACTIN as the loading control. G. Immunoblots showing phosphorylated BCR::ABL1 (pABL) and total ABL1 expression. BCR::ABL1 e6a3 exhibited increased tyrosine phosphorylation and autophosphorylation relative to native BCR::ABL1, with further increases in the presence of p.T315I and p.T315M gatekeeper mutations. Notably, p.T315M produced greater kinase activation than p.T315I. Quantification of total tyrosine phosphorylation and BCR::ABL1 autophosphorylation is presented in Supplementary Fig. 2I,J.

### *BCR::ABL1*^*e6a3*^ encodes a hyperactivated kinase and confers resistance to combination treatment

The e6a3 fusion deletes BCR residues T641–E902, including the C-terminal DBL homology (DH) region and the entire pleckstrin homology (PH) domain, as well as ABL1 exon 2, which encodes the CAP and 24 of 61 residues of SH3-domain (**Fig. 1C–E**). Our prior saturation-mutagenesis screen identified imatinib-resistance mutations in the exon 2-encoded CAP (E38– E60) and SH3 domain (N64–D71)^11^; introducing these mutations activated ABL1 kinase activity (**Supplementary Fig. 2A–B**). Other recent studies have likewise shown that deleting ABL1 exon 2 destabilizes the autoinhibited conformation and confers asciminib resistance^32-36^.

BCR::ABL1e6a3 was expressed as an approximately 200-kDa protein and showed greater auto- and transphosphorylation than p190 or p210 (**Fig. 1F–G**). Gatekeeper substitutions further increased activity: relative to p210, total tyrosine phosphorylation rose approximately 1.7-fold with T315I and 2.5-fold with T315M, while autophosphorylation increased 13- and 15-fold, respectively (**Fig. 1F–G, Supplementary Fig. 2I–J**). Thus, e6a3 encodes a hyperactivated BCR::ABL1 kinase; a co-occurring gatekeeper mutation further amplifies its enzymatic activity.

Proliferation assays showed that e6a3 variants conferred approximately 10-fold resistance to ponatinib and 5,000-fold resistance to asciminib (**Supplementary Fig. 3 and Table 2**).

Combining the drugs largely restored sensitivity to e6a3, although IC_50_ values remained above those for native BCR::ABL1. In contrast, e6a3 with gatekeeper mutation (T315I/M) exhibited near-complete resistance to asciminib based combinations (**Supplementary Fig. 3A–C and Table 2**), despite reported synergy against BCR::ABL1 and BCR::ABL1-T315I^30^. Predictably, E6a3 conferred resistance to type-II inhibitors (imatinib, nilotinib, ponatinib, and rebastinib/DCC-2036) and hypersensitivity to type-I inhibitors dasatinib and bosutinib while its gatekeeper variants resisted both classes (**Supplementary Fig. 3D–N and Supplementary Tables 2–8**).

The active-conformation gatekeeper selective inhibitors VX-680 and XL228 were more potent against e6a3 and BCR::ABL1^T315I^ than native BCR::ABL1, but neither suppressed e6a3/T315I or e6a3/T315M, with or without asciminib (**Supplementary Fig. 4 and Supplementary Tables 9– 10**). The failure of these inhibitors indicates that activity against the gatekeeper substitution alone is not sufficient, and that BCR::ABL1^e6a3/T315I^ cannot be suppressed by targeting with single conformation selective inhibitors. Together, these findings suggest that a gatekeeper-selective, conformation-tolerant inhibitor could address this compound-mutant state.

### Axitinib, ponatinib and asciminib suppress BCR::ABL1^**e6a3/T315I**^

Next, we investigated axitinib, a conformation-tolerant inhibitor with preferential activity against T315I^37^, as an alternative strategy to suppress the e6a3/T315I mutant. Axitinib binds wild-type ABL1 in the inactive DFG-out conformation and T315I in the active DFG-in conformation (**Fig. 2A–B, Supplementary Fig. 5A–F**)^37^. It also inhibited T315M, but with reduced potency, consistent with steric hindrance (**Fig. 2C**). Axitinib and ponatinib occupy distinct but partly overlapping ATP-site regions (**Fig. 2D–E**). As previously reported, axitinib was approximately 10-fold more active against BCR::ABL1T315I than native BCR::ABL1, whereas e6a3 conferred resistance^37^ (**Fig. 2F**); T315M had a higher IC_50_ than T315I (**Fig. 2C, F**). Notably, axitinib synergized with ponatinib, nilotinib, and asciminib, but combinations with type-I ABL inhibitors were inconsistent (**Fig. 2G–H, Supplementary Fig. 6, and Supplementary Tables 11–17**).

**Figure 2.**
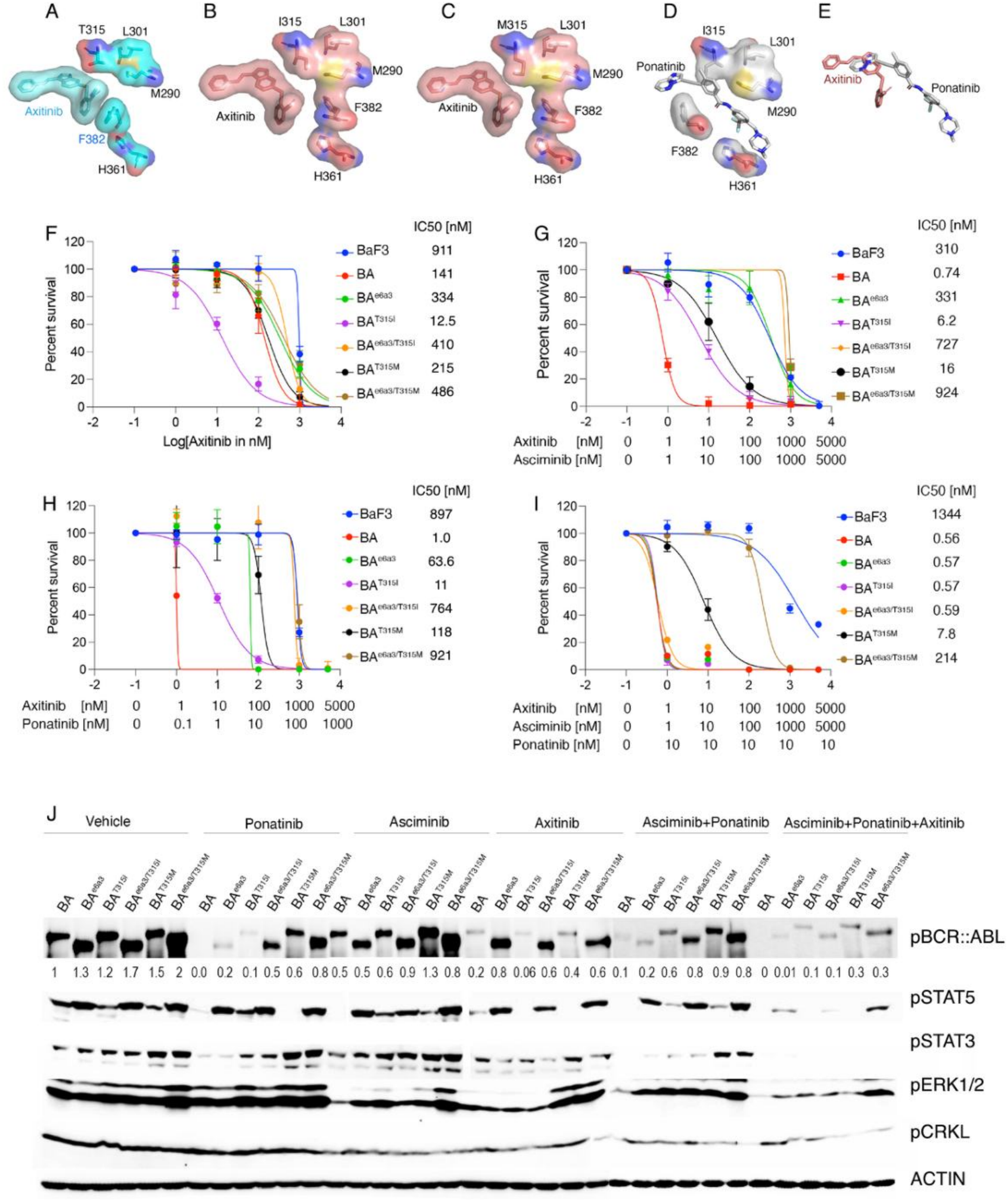
Addition of axitinib to ponatinib and asciminib overcomes resistance conferred by BCR::ABL1^e6a3/T315I^. **A**.Crystal structure of axitinib bound to wild-type ABL kinase in the DFG-out (inactive) conformation. Note disruption of the regulatory spine. **B**.Structure of axitinib bound to ABL1-T315I in the DFG-in (active) conformation. Note stabilized regulatory spine. **C**.Predicted model of axitinib binding to the ABL1 active site bearing the T315M mutation, indicating the modest steric clash introduced by methionine substitution. **D**.Ponatinib bound to the active site of ABL1 kinase in the DFG-out (inactive) conformation. **E**.Structural overlay showing that ponatinib and axitinib bind distinct sites within the active site with minimal overlap in their binding modes. **F**.Sigmoidal curve showing selective inhibition of BCR::ABL1^T315I^ by axitinib, with only modest inhibitory activity against native BCR::ABL1. In contrast, the BCR::ABL1^e6a3^ variant, alone or in combination with gatekeeper mutations, confers resistance to axitinib. **G**.Sigmoidal curve showing that axitinib combined with asciminib potently suppresses native BCR::ABL1 and its gatekeeper-resistant variants (T315I and T315M), whereas the BCR::ABL1^e6a3^ variant remains resistant. **F**.Sigmoidal curve demonstrating that axitinib combined with ponatinib suppresses BCR::ABL1^e6a3^ and potently inhibits native BCR::ABL1 and its gatekeeper mutants, while gatekeeper mutations in the BCR::ABL1^e6a3^ background remain resistant. **G**.Sigmoidal curve showing that the combination of axitinib and asciminib with low-dose ponatinib (10 nM) exhibits similar inhibitory activity against BCR::ABL1 and BCR::ABL1^e6a3^ variants harboring T315I mutations. In contrast, T315M variants display higher IC_50_ values, which can be suppressed at higher drug concentrations, albeit with a minimal therapeutic index. **H**.Immunoblots showing phospho–BCR::ABL1 levels in whole cell extracts treated with ponatinib, asciminib, and axitinib alone or in combination. Notably, the triple combination of ponatinib, asciminib, and axitinib potently inhibits BCR::ABL1 and BCR::ABL1^e6a3^ variants. Total actin is shown as a loading control in the bottom panel. Representative data are from three independent experiments.

Axitinib plus asciminib and low-dose ponatinib (10 nM) completely suppressed e6a3/T315I, with a subnanomolar IC_50_ of approximately 0.5 nM (**Fig. 2I**). The triple combination also suppressed T315M and other e6a3 gatekeeper variants, although at higher IC_50_ values, while retaining a substantial therapeutic window relative to parental BaF3 cells (**Fig. 2I**). Analysis of total tyrosine phosphorylation and BCR::ABL1 autophosphorylation confirmed inhibition of BCR::ABL1 kinase activity and downstream ERK1/2, STAT5, STAT3 and CRKL signaling, demonstrating effective blockade of BCR::ABL1-dependent survival pathways (**Fig. 2J and Supplementary Fig. 7**).

Thus, the triple combination overcame e6a3/T315I resistance.

### Axitinib, ponatinib and asciminib overcomes BCR::ABL1^e6a3/T315I^ resistance in human CD34^+^ cells

Because the enhanced kinase activity of p190 has been implicated in B-ALL transformation^38^, we tested whether e6a3 variants promote B-cell expansion. Expression of e6a3 and gatekeeper variants in primary human CD34^+^ cells (**Fig. 3A**) increased CD19^+^ cells to levels approaching those with p190 (**Fig. 3B**); this population remained approximately 30–40% during three weeks of culture (**Supplementary Fig. 8**). BIOMED-2 PCR for immunoglobulin heavy-chain V(D)J rearrangement^39^ detected 200–300-bp products in p190-expressing cells, but not vector- or p210-expressing cells. E6a3 alone yielded minimal products, whereas e6a3 with gatekeeper mutations, or gatekeeper mutations alone, showed robust rearrangement (**Fig. 3C, Supplementary Fig. 9**).

**Figure 3.**
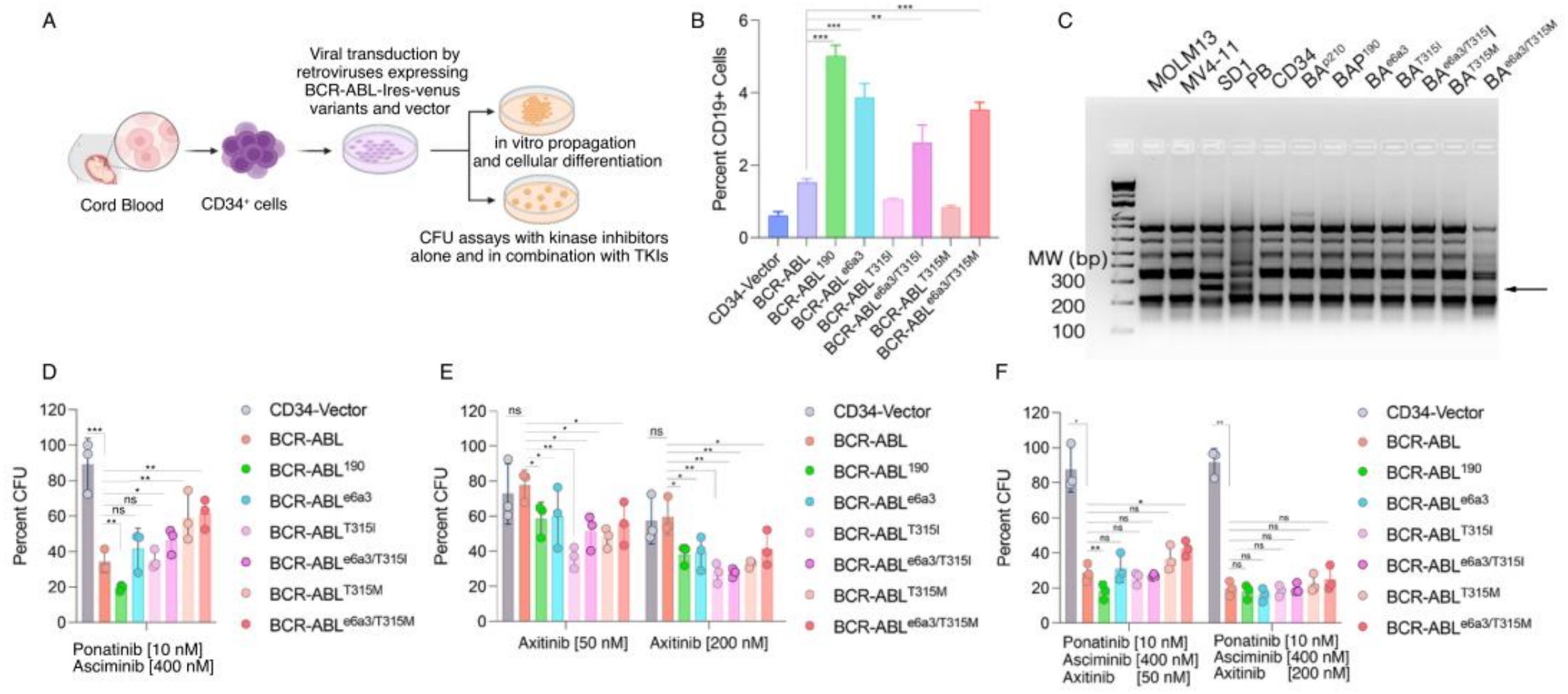
A combination of axitinib with ponatinib and asciminib overcomes resistance conferred by BCR::ABL1^e6a3^ and its gatekeeper variants in human cells. **A**. Schematic diagram showing isolation of CD34^+^ cells from human cord blood, followed by in vitro propagation for lineage differentiation and colony-forming unit (CFU) assays. **B**. Bar graph showing the percentage of CD19 positive cells derived from CD34 cells transduced to express BCR::ABL1 and its variants. Similar to BCR::ABL1p190, which is commonly associated with B-ALL, expression of BCR::ABL1^e6a3^ and its gatekeeper mutants increased the proportion of CD19-positive cells. **C**. Agarose gel showing V(D)J recombination PCR products in the SD1 B-cell line, peripheral blood B cells from a healthy donor (PB), and CB cells expressing BCR::ABL1 p210, p190, or e6a3 variants. Recombination products were detected in p190-expressing cells, at lower levels in e6a3-expressing cells, and were markedly increased in cells harboring gatekeeper mutations either alone or in combination with e6a3. Control CD34+ cells and AML cell lines (MOLM13, MV4-11) showed no detectable V(D)J recombination products. **D**. Bar graph showing the percent CFUs in cells treated with ponatinib and asciminib in combination. Notably, BCR::ABL1^e6a3^ and its variants, unlike BCR::ABL1^p190^ which is more sensitive to inhibition relative to native BCR::ABL1, confer resistance to dual ponatinib and asciminib treatment. **E**. Bar graph showing CFU percentages following treatment with axitinib at 50 nM (left panel) and 200 nM (right panel). Axitinib at 50 nM potently inhibits CFUs derived from BCR::ABL1^T315I^ cells, with modest activity against the other BCR::ABL1 variants and no activity against native BCR::ABL1. At 200 nM, axitinib significantly suppresses CFUs for all BCR::ABL1 variants except native BCR::ABL1. **F**. Bar graph showing that axitinib (50 nM) combined with ponatinib and asciminib significantly reduces CFUs for most variants except BCR::ABL1^T315M^ and BCR::ABL1^e6a3/T315M^. Strikingly, the triple combination with axitinib at 200 nM achieves potent inhibition of all BCR::ABL1 variants while preserving >90% CFU formation from the normal CD34^+^ cells, exhibiting a favorable therapeutic index. Representative data are from two independent experiments, presented as mean ± S.D. (n = 3); * = p < 0.05, ** = p < 0.01, and n.s. = not significant.

To examine the efficacy of the inhibitor combinations on human cells, we performed colony-forming unit (CFU) assays using individual TKIs and their combinations. As noted above, e6a3 variants resisted ponatinib plus asciminib (**Fig. 3D**), while axitinib alone selectively inhibited BCR::ABL1^T315I^ (**Fig. 3E**). Adding 50 nM axitinib to ponatinib and asciminib suppressed colonies expressing e6a3 and e6a3/T315I, but e6a3/T315M remained relatively resistant. At a higher axitinib concentration [200 nM], suppression extended across variants including e6a3/T315M while preserving more than 90% of the clonogenic capacity of normal CD34^+^ progenitors (**Fig**.

**3F**). Together, these findings demonstrate that the axitinib-based triple combination effectively suppresses BCR::ABL1^e6a3/T315I^ while preserving normal hematopoietic progenitors.

### Asciminib combinations select mutations disrupting BCR::ABL1 autoinhibition

To better define the mechanisms of resistance to asciminib-based dual therapy, we screened 20 million BaF3 cells per combination using asciminib (5 µM; approximately 5,000-fold above cellular IC_50_) with nilotinib, ponatinib, dasatinib, or bosutinib, each at approximately 1,000-fold above cellular IC_50_. Resistance emerged at similar frequencies across combinations with ponatinib, nilotinib, and dasatinib while bosutinib yielded significantly fewer clones (2; **Fig. 4A**). Asciminib plus ponatinib yielded 72 clones with 131 substitutions (77 BCR, 54 ABL1), and asciminib plus nilotinib yielded 54 clones with 60 substitutions (43 BCR, 17 ABL1) (**Fig. 4B; Supplementary Table 18A-B**). BCR mutations clustered in the DBL domain, DBL–PH linker, PH domain, and exons 13–14. ABL1 mutations affected the CAP, SH3, SH2, kinase N-lobe, P-loop, gatekeeper, hinge, myristoyl pocket, and a C-lobe regulatory structure we term the “hydrophobic girdle” (**Supplementary Results and Supplementary Fig. 10**). Both screens also recovered truncations spanning BCR exons 13–14 and ABL1 regulatory regions (**Supplementary Table 18A-B**). Regulatory alterations often co-occurred with gatekeeper or hinge variants (T315, F317, M318).

**Figure 4.**
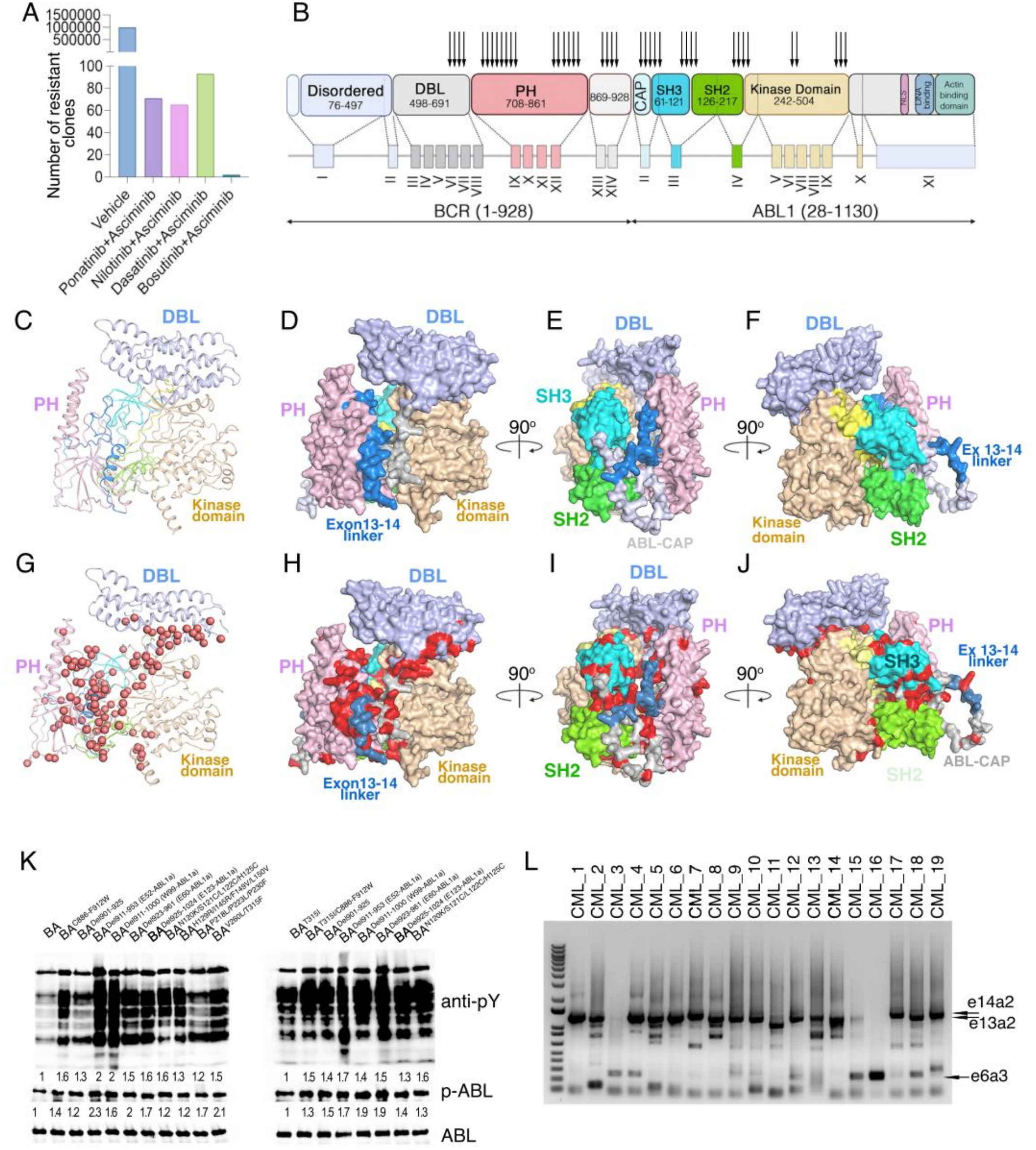
BCR-derived resistance mutations identified in saturation mutagenesis screen and in patients. **A**. Number of resistant BaF3 clones recovered from saturation mutagenesis screens performed with asciminib in combination with ponatinib, nilotinib, dasatinib, or bosutinib, relative to vehicle. Clone frequency was comparable across combinations, with the exception of asciminib plus bosutinib, which yielded only two clones under these conditions. Note split y-axis. **B**. Primary structure of BCR::ABL1, with the encoding exons shown below each protein domain. Mutations recovered in the screens are indicated by arrows above the domain in which they fall. Note clustering in the BCR DBL (498–691) and PH (708–861) domains and in the exon 13–14 linker (869–928), in addition to the ABL1 CAP, SH3, SH2, and kinase domains. Roman numerals denote the corresponding exons; complete mutation lists are given in Supplementary Table 18. **C–F**. AlphaFold3 model of full-length BCR::ABL1. (C) Ribbon representation; (D–F) surface representations related by successive 90° rotations. The BCR DBL (light blue) and PH (pink) domains pack against the ABL1 kinase domain (tan), while the exon 13–14 linker (blue) threads between PH domain, SH3 (cyan)–SH2 (green) and connecting with ABL1 CAP (gray), creating a composite autoinhibitory interface that is absent from the isolated ABL1 core. **G–J**. The same four views with all recovered resistance mutations mapped onto the model; Cα atoms shown as spheres in G). The substitutions concentrate at the DBL–kinase, PH–kinase, and linker–SH3/SH2 interfaces (red surfaces), indicating that they act by dismantling this interface. **K**. Immunoblot analysis of BaF3 cells expressing BCR::ABL1 (BA) carrying the compound exon 13–14 mutant C886–F912M (C886R, V887L, K888Q, Q890A, T891P, H893A, I895S, T898P, I899L, N900A, K901A, E902A, D903E, D904E, G911R, and F912W) or deletions spanning the exon 13–14 linker and ABL1 regulatory regions: ΔK901–Q925, ΔG911–E953 (ABL52–CAP), ΔF923–E961 (ABL60–CAP), ΔG911–W1000 (ABL99–SH3), and ΔQ925–E1024 (ABL123–SH3– SH2 linker). Each variant was expressed alone (left) or in combination with T315I (right). Cell lysates were probed with anti-phosphotyrosine (anti-pY), phospho-ABL1 (pABL), and total ABL1 antibodies. Values below each blot indicate band intensities normalized to total ABL1 and expressed relative to BA or BA-T315I, respectively. Note that deletions from CAP, SH3 and the compound exon 13–14 mutant show increased tyrosine phosphorylation and ABL1 autophosphorylation. As expected, greater kinase activation is exhibited by these variants in the T315I background. **L**. Agarose gel of the primary RT-PCR products amplified from 19 contemporary patients with TKI-resistant CML lacking kinase domain mutations (CML_1–CML_19); the PCR strategy and primers are given in the Supplementary Methods. All major and minor bands were gel-purified and sequenced. Arrows mark the e14a2, e13a2, and e6a3 products. The remaining minor bands corresponded to truncated and degraded sequences that did not match any exon-skipping event, and most likely reflect template quality and the amplification difficulty of the GC-rich BCR sequence. The e6a3 transcript was detected in CML_3, CML_4, CML_15, CML_16, CML_18, and CML_19, all of whom received asciminib except CML_18. Patient-level mutation calls across the retained BCR regions are provided in Supplementary Table 19.

Asciminib plus dasatinib yielded 93 clones with 19 substitutions, largely in the kinase N-lobe (K245E, H246R, Y253D, T267R, Q300E), gatekeeper/hinge (T315I/M, F317V, M318V), hydrophobic girdle, and myristoyl pocket (F497V/G/R, E499–Q513) (**Supplementary Table 18C**). Of the two resistant clones that emerged with asciminib plus bosutinib, one harbored the T315I gatekeeper mutation while the other had no detectable mutation (**Supplementary Table 18D**). Notably, neither dasatinib nor bosutinib in combination with asciminib yielded BCR mutations (**Supplementary Tables 18c–d**). Thus, resistance against asciminib and type-I inhibitors largely mapped to ABL1, whereas asciminib and type-II partners selected compound mutations affecting both BCR and ABL1 regulatory regions, reminiscent of the clinical BCR::ABL1^e6a3/T315I^ variant.

AlphaFold3 modeling predicted a compact assembly in which BCR DBL and PH domains interact with SH3, SH2, and kinase domains of ABL1, potentially stabilizing the autoinhibited conformation (**Fig. 4C–F; Supplementary Results and Supplementary Fig. 11A–D**). DBL packs against the kinase N-lobe, hindering SH2-mediated activation while the PH domain stabilizes SH2 interactions with the kinase C-lobe. An exon 13-encoded helix packs between the PH–SH3–SH2 interface and the kinase C-lobe, further supporting the cooperative roles of the DBL and PH domains in maintaining ABL1 autoinhibition. Strikingly, mapping resistance mutations onto this model revealed pronounced clustering at the DBL–kinase N-lobe, PH–SH2 and PH–exon 13 interfaces (**Fig. 4G–J**). This distribution implicates BCR-mediated interdomain contacts in ABL1 autoinhibition, and suggests that their disruption promotes kinase activation.

To test this model, we engineered frequent exon 13 compound mutants (C886–F912W) and deletions spanning exon 13 to the SH3–SH2 linker, in native and T315I backgrounds (**Fig. 4K**). Mutations are numbered according to full-length BCR::ABL1, with corresponding ABL1a numbering in parentheses. All deletions and the composite mutant increased autophosphorylation and total tyrosine phosphorylation; activation was greater in the T315I background (**Fig. 4K**). These findings provide evidence that BCR mutations or deletions relieve BCR-mediated autoinhibition, whereas T315I confers an additive increase in kinase activity.

These variants conferred resistance to asciminib, nilotinib, and ponatinib alone and in combination, but remained sensitive to dasatinib and bosutinib. In contrast, these variants withT315I, conferred resistance to all combinations across every drug class (**Supplementary Fig. 12**).

### Resistant patients harbor mutations in BCR

We sequenced the full BCR::ABL1 transcript in 25 resistant samples lacking kinase-domain mutations: 19 contemporary cases (12 with resistance to asciminib) and six imatinib-resistant cases from 2013 (**Fig. 4L; Supplementary Table 19**). The contemporary cohort harbored mutations in both BCR and ABL1, including substitutions in the CAP (3 patients), SH3 (14 patients), and SH3–SH2 connector or SH2 domain (3 patients). BCR mutations mirrored the screen, with a mutation in the DBL domain (K662E), and pronounced clustering in the PH domain (including A722P, R726G, C737W, D752E, K806E, D851E, Y852 substitutions, and R862P), and exon 13–14 region (C886 substitutions, K888R, H893A, I899V, E902D). Five of six archived imatinib-resistant cases had BCR variants, all in the PH or exon 13–14 regions, at interfaces implicated in autoinhibition.

We detected e6a3 in six patients (CML_3, CML_4, CML_15, CML_16, CML_18, and CML_19), four of whom had received asciminib. CML_16 initially had e13a2 but, after one year of asciminib, had lost that transcript and retained only e6a3 (**Fig. 4L**). The two patients with p190 B-ALL (CML_3 and CML_15) also carried a minor e13a2 population; in CML_3, this appeared to give rise to e6a3 during asciminib treatment (**Fig. 4L and Supplementary Fig. 13**). These findings associate BCR mutations with imatinib resistance and suggest that asciminib selects hyperactivated kinases with disrupted BCR-mediated autoinhibition. Asciminib-based combinations can select for compound mutations involving BCR, gatekeeper residue, hinge or hydrophobic girdle substitutions that impair drug binding across inhibitor classes.

## Discussion

Resistance to TKI therapy remains a critical clinical challenge, and the mutations that drive resistance differ by drug class. Inhibitors targeting the inactive BCR::ABL1 kinase conformation (type II: imatinib, nilotinib, ponatinib, and rebastinib)^11-14^ principally select for mutations that activate the kinase, whereas inhibitors targeting the active conformation (dasatinib and bosutinib) are largely limited to mutations that block drug binding^16,26^. Our findings show that asciminib selects mutations in BCR (DBL, PH, and exon 13) and in ABL1 regulatory regions (CAP, SH3, SH2, hydrophobic girdle, and myristoyl pocket), particularly in combination therapy. Deletion or mutation of BCR-encoded residues enhances kinase activity, and structural modeling suggests that this activation results from disruption of BCR-mediated interdomain contacts that stabilize the autoinhibited conformation of ABL1. The enhanced kinase activity of e6a3 seemingly accounts for the preferential expansion of B-lineage cells, as increased kinase activity of p190 has been similarly implicated in B-cell proliferation^38^.

Disruption of BCR-mediated autoinhibition—by mutation, deletion as in e6a3, or exon 13 helix disruption—may be especially consequential when the myristoyl pocket is targeted. Asciminib depends on SH2 docking at the C-lobe to disrupt the hydrophobic girdle and stabilize the inactive conformation. Although this vulnerability is not exclusive to asciminib, the higher frequency of BCR mutations under asciminib-based selection suggests that myristoyl-pocket engagement accentuates it. Given that almost half of patients with CML who develop resistance lack a kinase-domain mutation^40,41^, we expect that a proportion of these patients harbor alterations in BCR^40,41^. Resistance surveillance should therefore assess the full BCR::ABL1 transcript, particularly in patients receiving asciminib or progressing on type-II inhibitors without an identifiable kinase-domain mutation.

The AlphaFold 3 model predicts that the BCR DBL domain packs against the kinase N-lobe, potentially displacing SH2 from the N-lobe activating interface, while the PH domain stabilizes SH2 docking to the C-lobe through interactions involving the hydrophobic girdle. Mutations cluster at these interfaces, supporting a role for BCR as an active regulator of autoinhibition rather than solely an oligomerization module. Because asciminib depends on this regulatory arrangement to stabilize the inactive state, any lesion that prevents SH2 from docking at the C-lobe renders the drug ineffective, which explains why variants from BCR and ABL1 allosteric regions were profoundly resistant to asciminib monotherapy.

Resistance also depended on the ATP-site partner: type-I combinations largely restricted mutations to ABL1, whereas type-II combinations selected mutations across the BCR regulatory scaffold. Notably, asciminib plus bosutinib markedly suppressed the emergence of resistance, suggesting that bosutinib either stabilizes a distinct kinase conformation or its unique poly-pharmacology mitigates resistance. These findings indicate that the choice of ATP-site inhibitor may influence both the efficacy of asciminib-based combinations and the spectrum of mutations that emerge under treatment. Our data provide a rationale for evaluating asciminib plus bosutinib as a strategy to suppress resistance, while resistance conferred by p.T315I can be targeted by axitinib-based combinations (**Fig. 3 and Supplementary Fig. 14**). However, these combinations are unlikely to overcome resistance driven by T315M, highlighting an important limitation and the need for development of additional therapeutics. Another limitation of our study is that a co-crystal structure of an inhibitor bound to the exon 2-deficient protein, which would be definitive, is not yet available; our structural conclusions for BCR::ABL1^e6a3^ therefore rely on biochemical data and structural modeling.

In summary, we report a previously unrecognized role for BCR in ABL1 autoinhibition and therapeutic resistance. Our findings support clinical evaluation of asciminib–bosutinib and axitinib-based triple combinations with bosutinib or ponatinib, and expanded mutation surveillance encompassing BCR and ABL1 allosteric regulatory regions.

## Supporting information

Supplementary ymaterials and methods

## Acknowledgements

This study was supported by grants to MA from the National Cancer Institutes at NIH (RO1CA211594) and (RO1CA250516).

## Author Contribution

M.A. and G.Q.D. conceptualized the resistance mechanisms, and M.A., G.Q.D. and M.K. wrote the manuscript. M.A., Z.K., M.K., J.M, J.S., S.A., A.R., A.A, R.S., A.K., N.S., and N.A. performed the experiments and analyzed the data. M. A performed the in-silico docking studies, and N.N. and M.A. performed the alphaFold modeling. V.N, G.G.,M.D.L.R. and S.R. performed experiments on patient samples. T.L. provided CML patient samples. V.N. obtained clinical materials, and V.N. and N.N. edited the manuscript. All authors read and approved the manuscript.

