## Supplementary tables 1-17 for "BCR Mutation Mediates Resistance to Asciminib in BCR::ABL1-positive Leukemia"

### Supplemental Tables:

**Supplemental Table 1. Comparison of Genomic Findings in the Two Blast Crises**

| Feature / Gene | Initial e13a2 Blast Crisis | Blast Crisis e6a3 post asciminib + ponatinib |
|---|---|---|
| ***ABL1*** | c.749G>A (p.G250E)<br>VAF 24.1% | c.944C>T (p.T315I)<br>VAF 33.3% |
| ***BCORL1*** | c.3607+2T>C (splice variant)<br>VAF 4.3% | c.3607+2T>C (splice variant)<br>VAF 67.3% |
| ***DNMT3A*** | c.1627G>T (p.G543C)<br>VAF 52.6% | c.1627G>T (p.G543C)<br>VAF 45.7% |
| ***DNMT3A*** | Not detected | c.2014delG (p.V672Wfs*33)<br>VAF 2.3% |
| ***SF3B1*** | Not detected | c.1998G>T (p.K666N)<br>VAF 2.0% |
| ***IKZF1*** | No deletion detected | 1-copy deletion (7p) |
| ***RUNX1*** | No deletion detected | 1-copy deletion (21q) |

| Supplemental Table 2 | Asciminib | Ponatinib | Pon+Asc | Pon+Asc | Pon+Asc |
|---|---|---|---|---|---|
| | IC50[nM] | IC50[nM] | Asc IC50 [nM] | Pon IC50 [nM] | CI |
| BaF3 | 4834 | 136.2 | 136.1 | 13.61 | 0.12808132 |
| BaF3-BCRABL | 0.6137 | 0.1734 | 0.1561 | 0.01561 | 0.34438188 |
| BaF3-BCRABL$^{e6a3}$ | 2549 | 1.761 | 0.2169 | 0.02169 | 0.01240196 |
| BaF3-BCRABL$^{T315I}$ | 30.07 | 1.108 | 0.548 | 0.0548 | 0.06768263 |
| BaF3-BCRABL$^{e6a3/T315I}$ | 4758 | 17.23 | 1.988 | 0.1988 | 0.01195584 |
| BaF3-BCRABL$^{T315M}$ | 394.1 | 81.64 | 2.641 | 0.2641 | 0.00993628 |
| BaF3-BCRABL$^{e6a3/T315M}$ | 8333 | 788.6 | 113.9 | 11.39 | 0.02811186 |

| Supplemental Table 3 | Imatinib | Nilotinib | Asciminib | Nilo+Asc | Nilo+Asc |
|---|---|---|---|---|---|
| | IC50[nM] | IC50[nM] | IC50[nM] | IC50[nM] | CI |
| BaF3 | 64757 | >5000 | 4834 | 600.8 | 0.24444631 |
| BaF3-BCRABL | 239.7 | 2.217 | 0.6137 | 0.6073 | 1.26350018 |
| BaF3-BCRABL$^{e6a3}$ | 4433 | 14.17 | 2549 | 11.06 | 0.78486119 |
| BaF3-BCRABL$^{T315I}$ | 5196 | 2941 | 30.07 | 34.65 | 1.16409298 |
| BaF3-BCRABL$^{e6a3/T315I}$ | 20347 | >5000 | 4758 | 1040 | 0.42657923 |
| BaF3-BCRABL$^{T315M}$ | 588614 | >5000 | 394.1 | 101 | 0.27648013 |
| BaF3-BCRABL$^{e6a3/T315M}$ | 24689 | >5000 | 8333 | 2431 | 0.77793167 |

| Supplemental Table 4 | DCC2036 | Asciminib | DCC2036+Asc | DCC2036+Asc |
|---|---|---|---|---|
| | IC50[nM] | IC50[nM] | IC50[nM] | CI |
| BaF3 | 1011 | 4834 | 701 | 0.83838738 |
| BaF3-BCRABL | 3.817 | 0.6137 | 0.6551 | 1.2390866 |
| BaF3-BCRABL$^{e6a3}$ | 31.08 | 2549 | 19.91 | 0.6484158 |

| | | | | |
|---|---|---|---|---|
| BaF3-BCRABL$^{T315I}$ | 22.24 | 30.07 | 4.913 | 0.38429371 |
| BaF3-BCRABL$^{e6a3}$/$^{T315I}$ | 295 | 4758 | 67.42 | 0.24271219 |
| BaF3-BCRABL$^{T315M}$ | 745.4 | 394.1 | 34.03 | 0.13200198 |
| BaF3-BCRABL$^{e6a3/T315M}$ | 1742 | 8333 | 818.1 | 0.56780853 |

| Supplemental Table 5 | Dasatinib | Asciminib | Das+Asc | Das+Asc |
|---|---|---|---|---|
| | IC50[nM] | IC50[nM] | IC50[nM] | CI |
| BaF3 | 1015 | 4834 | 336.9 | 0.40161502 |
| BaF3-BCRABL | 1.155 | 0.6137 | 0.1571 | 0.39200558 |
| BaF3-BCRABL$^{e6a3}$ | 0.6701 | 2549 | 0.7058 | 1.05355252 |
| BaF3-BCRABL$^{T315I}$ | 1906 | 30.07 | 9.128 | 0.30834745 |
| BaF3-BCRABL$^{e6a3}$/$^{T315I}$ | 1345 | 4758 | 1109 | 1.05761644 |
| BaF3-BCRABL$^{T315M}$ | 2083 | 394.1 | 6.446 | 0.01945083 |
| BaF3-BCRABL$^{e6a3/T315M}$ | 1130 | 8333 | 1184 | 1.18987329 |

| Supplemental Table 6 | Dasatinib | Ponatinib | Das+Pon | Das+Pon | Das+pon |
|---|---|---|---|---|---|
| | IC50[nM] | IC50[nM] | IC50 Das [nM] | IC50 Pon [nM] | CI |
| BaF3 | 1015 | 136.2 | 999.8 | 82.39 | 1.58994387 |
| BaF3-BCRABL | 1.155 | 0.1734 | 0.2251 | 0.02251 | 0.32470723 |
| BaF3-BCRABL$^{e6a3}$ | 0.6701 | 1.761 | 0.8979 | 0.08979 | 1.39093734 |
| BaF3-BCRABL$^{T315I}$ | 1906 | 1.108 | 12.44 | 1.243 | 1.12836791 |
| BaF3-BCRABL$^{e6a3}$/$^{T315I}$ | 1345 | 17.23 | 97.61 | 9.734 | 0.63751735 |
| BaF3-BCRABL$^{T315M}$ | 2083 | 81.64 | 377 | 37.71 | 0.64289489 |
| BaF3-BCRABL$^{e6a3/T315M}$ | 1130 | 788.6 | 1529 | 180.4 | 1.58185717 |

| Supplemental Table 7 | Asciminib | Bosutinib | Bos+Asc | Bos+Asc |
|---|---|---|---|---|
| | IC50[nM] | IC50[nM] | IC50[nM] | CI |
| BaF3 | 4834 | 1105 | 522.1 | 0.58049448 |
| BaF3-BCRABL | 0.6137 | 46.79 | 1.214 | 2.00411094 |
| BaF3-BCRABL$^{e6a3}$ | 2549 | 21.11 | 100.7 | 4.80975675 |
| BaF3-BCRABL$^{T315I}$ | 30.07 | 1027 | 134.1 | 4.59016877 |
| BaF3-BCRABL$^{e6a3}$/$^{T315I}$ | 4758 | 1235 | 999.3 | 1.01917502 |
| BaF3-BCRABL$^{T315M}$ | 394.1 | 1200 | 301.4 | 1.01594718 |
| BaF3-BCRABL$^{e6a3/T315M}$ | 8333 | 1128 | 1072 | 1.07899976 |

| Supplemental Table 8 | Ponatinib | Bosutinib | Bos+Pon | Bos+Pon | Bos+pon |
|---|---|---|---|---|---|
| | IC50[nM] | IC50[nM] | IC50 Das [nM] | IC50 Pon [nM] | CI |
| BaF3 | 136.2 | 1105 | 114.3 | 1098 | 1.83287221 |
| BaF3-BCRABL | 0.1734 | 46.79 | 0.3281 | 2.401 | 1.94347125 |
| BaF3-BCRABL$^{e6a3}$ | 1.761 | 21.11 | 1.446 | 13.2 | 1.44642043 |
| BaF3-BCRABL$^{T315I}$ | 1.108 | 1027 | 3.345 | 33.42 | 3.05149445 |

| | | | | | |
|---|---|---|---|---|---|
| BaF3-BCRABL$^{e6a3}$/$^{T315I}$ | 17.23 | 1235 | 70.3 | 339.5 | 4.35499165 |
| BaF3-BCRABL$^{T315M}$ | 81.64 | 1200 | 78.55 | 821.1 | 1.64640091 |
| BaF3-BCRABL$^{e6a3/T315M}$ | 788.6 | 1128 | 232.6 | 1000 | 1.1814779 |

| Supplemental Table 9 | VX680 | Asciminib | Vx+Asc | VX680+Asc |
|---|---|---|---|---|
| | | IC50[nM] | IC50 | CI |
| BaF3 | 132.1 | 4834 | 18.76 | 0.14589447 |
| BaF3-BCRABL | 86.07 | 0.6137 | 1.5 | 2.46161865 |
| BaF3-BCRABL$^{e6a3}$ | 28.38 | 2549 | 4.699 | 0.16741782 |
| BaF3-BCRABL$^{T315I}$ | 28.77 | 30.07 | 13.41 | 0.91206996 |
| BaF3-BCRABL$^{e6a3}$/$^{T315I}$ | 96.74 | 4758 | 47.23 | 0.49814228 |
| BaF3-BCRABL$^{T315M}$ | 85.43 | 394.1 | 27.87 | 0.3969501 |
| BaF3-BCRABL$^{e6a3/T315M}$ | 139.2 | 8333 | 47.61 | 0.34773929 |

| Supplemental Table 10 | XL228 | Asciminib | XL+Asc | XL228+Asc |
|---|---|---|---|---|
| | IC50 | IC50[nM] | IC50 | CI |
| BaF3 | 69.87 | 4834 | 6.76 | 0.09814954 |
| BaF3-BCRABL | 18.5 | 0.6137 | 1.299 | 2.1868856 |
| BaF3-BCRABL$^{e6a3}$ | 8.14 | 2549 | 5.002 | 0.61645865 |
| BaF3-BCRABL$^{T315I}$ | 16.37 | 30.07 | 1.549 | 0.14613745 |
| BaF3-BCRABL$^{e6a3}$/$^{T315I}$ | 93.28 | 4758 | 2.207 | 0.0241238 |
| BaF3-BCRABL$^{T315M}$ | 88.06 | 394.1 | 36.22 | 0.50321608 |
| BaF3-BCRABL$^{e6a3/T315M}$ | 111.2 | 8333 | 2.165 | 0.01972924 |

| Supplemental Table 11 | Nilotinib | Axitinib | Nilo+Ax | Nilo+Ax |
|---|---|---|---|---|
| | IC50[nM] | IC50[nM] | IC50[nM] | CI |
| BaF3 | 5000 | 911 | 227.4 | 0.2950958 |
| BaF3-BCRABL | 2.217 | 141 | 0.8297 | 0.3801289 |
| BaF3-BCRABL$^{e6a3}$ | 14.17 | 778.1 | 9.856 | 0.7082207 |
| BaF3-BCRABL$^{T315I}$ | 2941 | 12.5 | 5.298 | 0.4256414 |
| BaF3-BCRABL$^{e6a3}$/$^{T315I}$ | 5000 | 410 | 150.1 | 0.3961176 |
| BaF3-BCRABL$^{T315M}$ | 5000 | 215 | 25.69 | 0.1246264 |
| BaF3-BCRABL$^{e6a3/T315M}$ | 5000 | 486 | 366.7 | 0.8278667 |

| Supplemental Table 12 | DCC2036 | Axitinib | DCC2036+Axi | DCC2036+Ax |
|---|---|---|---|---|
| | IC50[nM] | IC50[nM] | IC50[nM] | CI |
| BaF3 | 1011 | 911 | 850.7 | 1.7752531 |
| BaF3-BCRABL | 3.817 | 141 | 1.795 | 0.4829951 |
| BaF3-BCRABL$^{e6a3}$ | 31.08 | 778.1 | 77.89 | 2.6062161 |
| BaF3-BCRABL$^{T315I}$ | 22.24 | 12.5 | 7.59 | 0.948477 |
| BaF3-BCRABL$^{e6a3}$/$^{T315I}$ | 295 | 410 | 82.67 | 0.4818714 |

| | | | | |
|---|---|---|---|---|
| BaF3-BCRABL$^{T315M}$ | 745.4 | 215 | 25.42 | 0.1523351 |
| BaF3-BCRABL$^{e6a3/T315M}$ | 1742 | 486 | 676.5 | 1.780322 |

| Supplemental Table 13 | Dasatinib | Axitinib | Das+Ax | Das+Ax |
|---|---|---|---|---|
| | IC50[nM] | IC50[nM] | IC50[nM] | CI |
| BaF3 | 1015 | 911 | 200.3 | 0.4172082 |
| BaF3-BCRABL | 1.155 | 141 | 0.7242 | 0.6321492 |
| BaF3-BCRABL$^{e6a3}$ | 0.6701 | 778.1 | 0.5669 | 0.8467218 |
| BaF3-BCRABL$^{T315I}$ | 1906 | 12.5 | 13.14 | 1.058094 |
| BaF3-BCRABL$^{e6a3}$/$^{T315I}$ | 1345 | 410 | 55.45 | 0.1764707 |
| BaF3-BCRABL$^{T315M}$ | 2083 | 215 | 131.1 | 0.6727055 |
| BaF3-BCRABL$^{e6a3/T315M}$ | 1130 | 486 | 399.5 | 1.1755563 |

| Supplemental Table 14 | Bosutinib | Axitinib | Bos+Ax | Bos+Ax |
|---|---|---|---|---|
| | IC50[nM] | IC50[nM] | IC50[nM] | CI |
| BaF3 | 1105 | 911 | 977.8 | 1.9582129 |
| BaF3-BCRABL | 46.79 | 141 | 18.73 | 0.5331361 |
| BaF3-BCRABL$^{e6a3}$ | 21.11 | 778 | 93.33 | 4.5410889 |
| BaF3-BCRABL$^{T315I}$ | 1027 | 12.5 | 30.83 | 2.4964195 |
| BaF3-BCRABL$^{e6a3}$/$^{T315I}$ | 1235 | 410 | 468.7 | 1.5226849 |
| BaF3-BCRABL$^{T315M}$ | 1200 | 215 | 80.21 | 0.4399114 |
| BaF3-BCRABL$^{e6a3/T315M}$ | 1128 | 486 | 622.4 | 1.8324315 |

| Supplemental Table 15 | VX680 | Axitinib | VX+Axi | VX680+Axi |
|---|---|---|---|---|
| | | IC50[nM] | IC50 | CI |
| BaF3 | 132.1 | 911 | 11.56 | 0.1001988 |
| BaF3-BCRABL | 86.07 | 141 | 7.969 | 0.1491052 |
| BaF3-BCRABL$^{e6a3}$ | 28.38 | 778.1 | 8.49 | 0.3100655 |
| BaF3-BCRABL$^{T315I}$ | 28.77 | 12.5 | 14.23 | 1.6330124 |
| BaF3-BCRABL$^{e6a3}$/$^{T315I}$ | 96.74 | 410 | 8.338 | 0.1065264 |
| BaF3-BCRABL$^{T315M}$ | 85.43 | 215 | 12.38 | 0.2024954 |
| BaF3-BCRABL$^{e6a3/T315M}$ | 139.2 | 486 | 9.287 | 0.085826 |

| Supplemental Table 16 | XL228 | Axitinib | XL+Axi | XL228+Axi |
|---|---|---|---|---|
| | IC50 | IC50[nM] | IC50 | CI |
| BaF3 | 69.87 | 911 | 23.6 | 0.3636757 |
| BaF3-BCRABL | 18.5 | 141 | 10.91 | 0.6671056 |
| BaF3-BCRABL$^{e6a3}$ | 8.14 | 778.1 | 75.06 | 9.317596 |
| BaF3-BCRABL$^{T315I}$ | 16.37 | 12.5 | 18.07 | 2.5494485 |
| BaF3-BCRABL$^{e6a3}$/$^{T315I}$ | 93.28 | 410 | 12.14 | 0.1597556 |
| BaF3-BCRABL$^{T315M}$ | 88.06 | 215 | 46.8 | 0.7491302 |

| | | | | |
|---|---|---|---|---|
| BaF3-BCRABL$^{e6a3/T315M}$ | 111.2 | 486 | 251.9 | 2.7836005 |

| Supplemental Table 17 | Asciminib | Ponatinib | Axitinib | Asc+Pon | Axi+Pon | Pon+Ax+As |
|---|---|---|---|---|---|---|
| | IC50[nM] | IC50[nM] | IC50[nM] | IC50[nM] | IC50[nM] | IC50[nM] |
| BaF3 | 4834 | 136.2 | 911 | 136.1 | 897.1 | 1344 |
| BaF3-BCRABL | 0.6137 | 0.1734 | 141 | 0.1561 | 1.007 | 0.5618 |
| BaF3-BCRABL$^{e6a3}$ | 2549 | 1.761 | 778.1 | 0.2169 | 63.67 | 0.571 |
| BaF3-BCRABL$^{T315I}$ | 30.07 | 1.108 | 12.5 | 0.548 | 10.76 | 0.5793 |
| BaF3-BCRABL$^{e6a3}$/$^{T315I}$ | 4758 | 17.23 | 410 | 1.988 | 764 | 0.5925 |
| BaF3-BCRABL$^{T315M}$ | 394.1 | 81.64 | 215 | 2.641 | 117.7 | 7.87 |
| BaF3-BCRABL$^{e6a3/T315M}$ | 8333 | 788.6 | 486 | 113.9 | 921.5 | 213.6 |
