## Supplementary Figures for "BCR Mutation Mediates Resistance to Asciminib in BCR::ABL1-positive Leukemia"

A

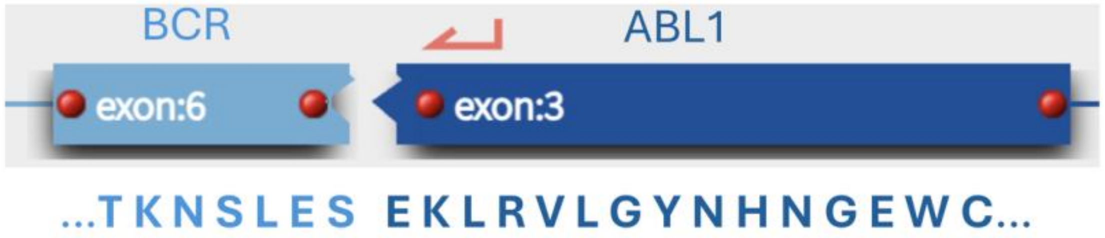


B

| Days | Log reduction (MR) | B2A2 (e13a2) IS (%) | Oncomine e13a2 (# reads) | Oncomine e6a3 (# reads) | Anchored Multiplex PCR e13a2 (# reads) | Anchored Multiplex PCR e6a3 (# reads) |
| --- | --- | --- | --- | --- | --- | --- |
| **0** | **0.00** | **>50** | **40,380** | **0** | **482** | **0** |
| **28** | −0.65 | 22.5282 | NA | NA | NA | NA |
| **70** | −3.38 | 0.0415 | NA | NA | NA | NA |
| **109** | −3.84 | 0.0145 | NA | NA | NA | NA |
| **150** | −3.85 | 0.0142 | NA | NA | NA | NA |
| **245** | −4.19 | 0.0064 | NA | NA | NA | NA |
| **263** | **−3.91** | **0.0123** | **21** | **192,361** | **0** | **1,301** |
| **264** | −3.79 | 0.0161 | NA | NA | NA | NA |

C

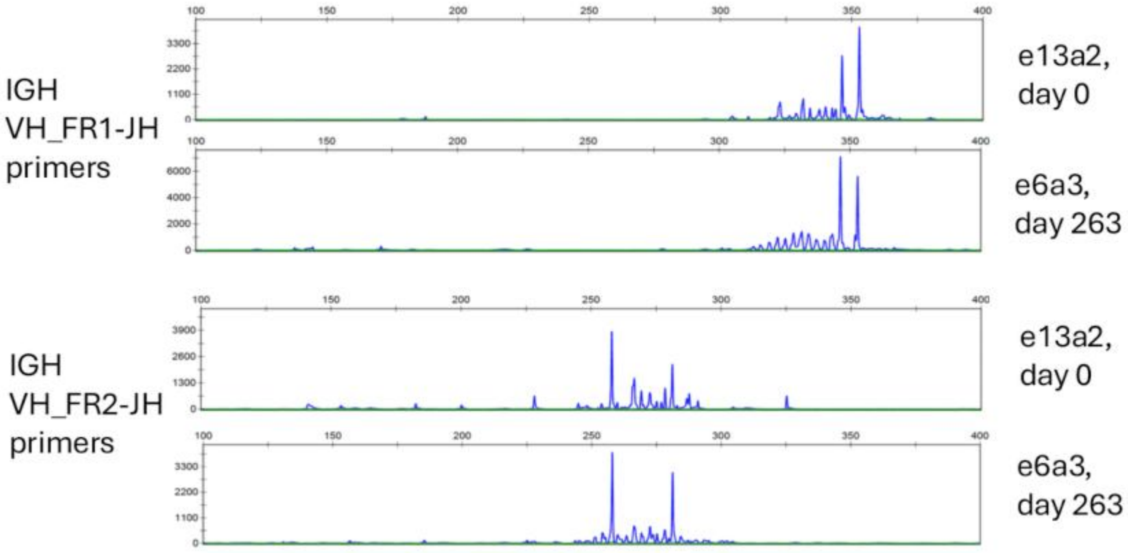


D

**Array result:** arr[GRCh37] 9q34.12(133,630,370_133,731,186)x1, 22q11.23(23,613,964_23,654,064)x1

**ABL1 region, 9q34.12:** heterozygous deletion, ~101 kb

**BCR region, 22q11.23:** heterozygous deletion, ~40 kb

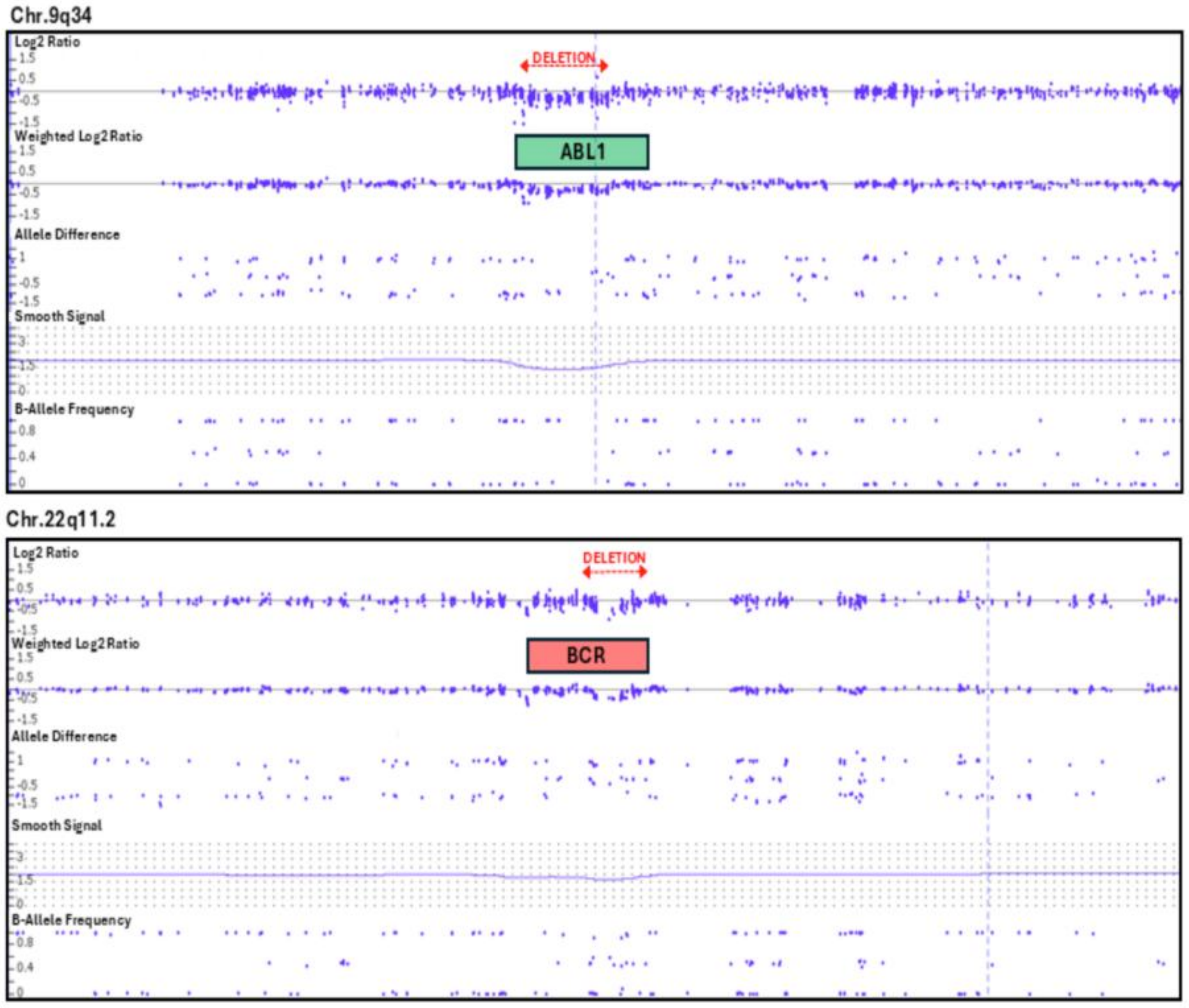


E **e13a2: BCR exon 13 → ABL1 exon 2**

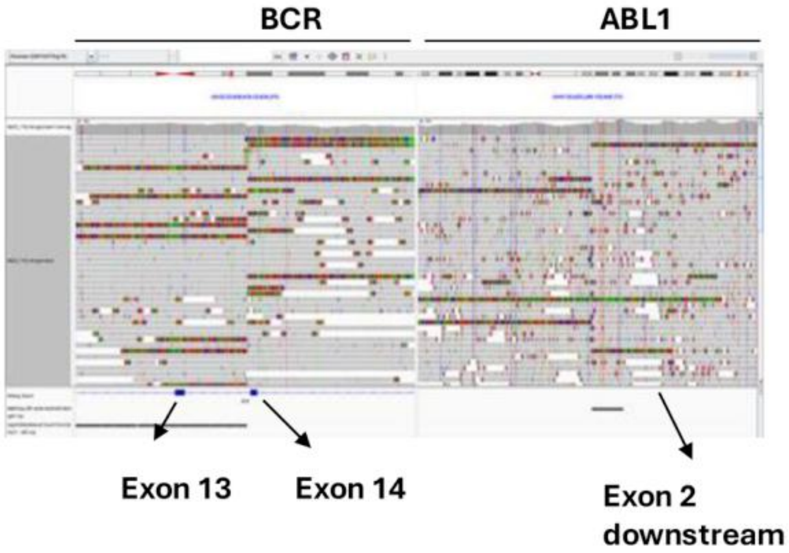


F **e13a2: breakpoint split reads**

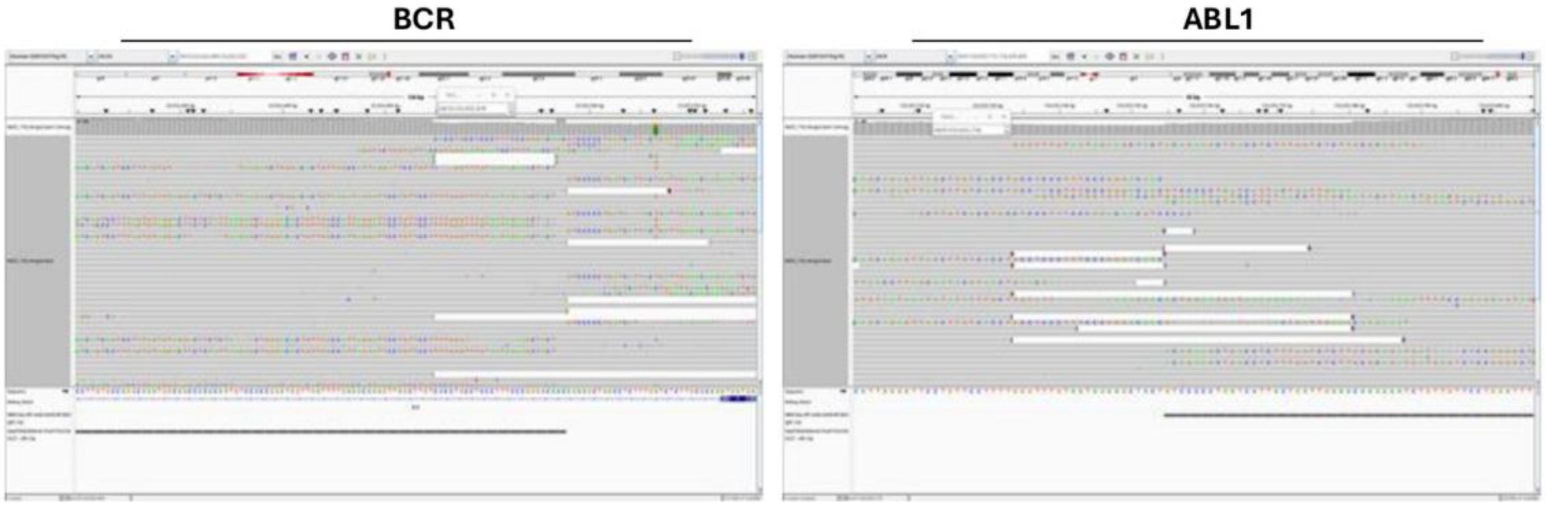


**BCR breakpoint: chr22:23,632,470**

**ABL1 breakpoint: chr9:133,635,734**

G **e6a3: BCR exon 6 → ABL1 exon 3**

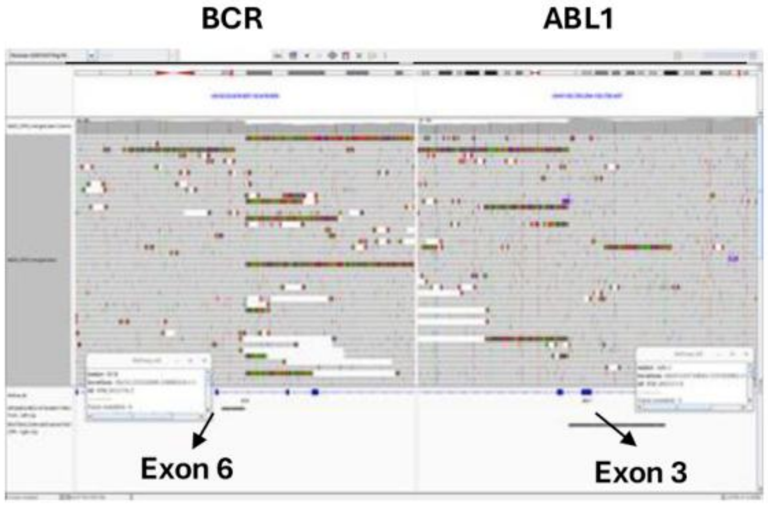


H **e6a3: breakpoint split reads**

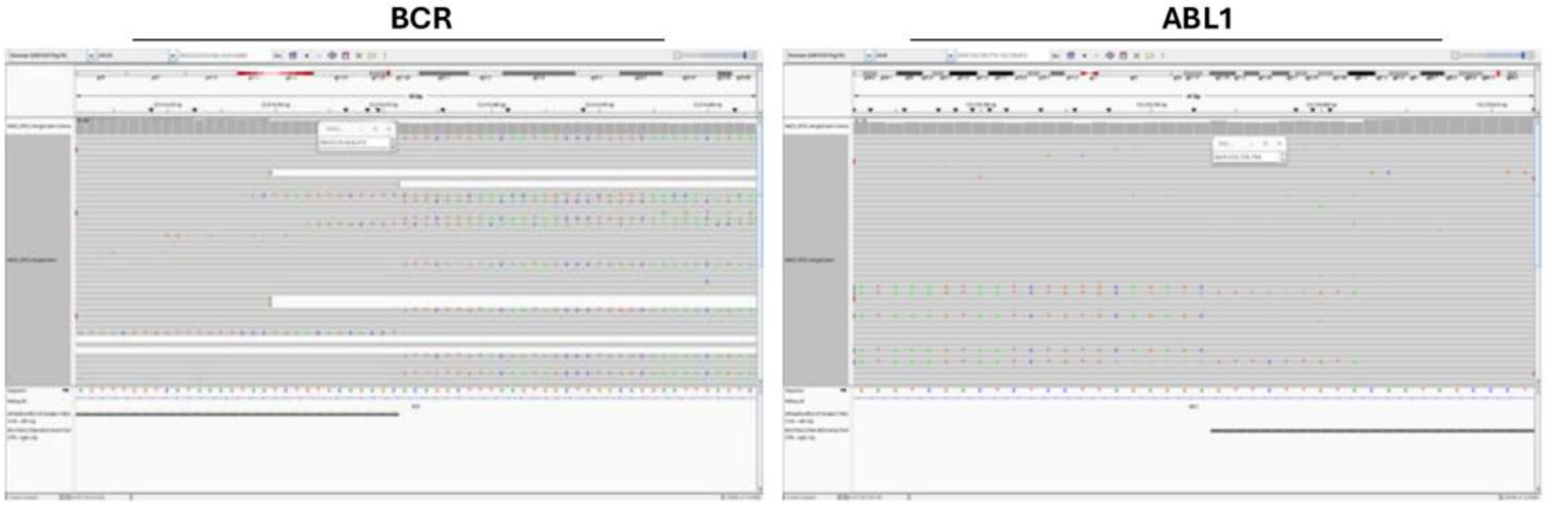


**BCR breakpoint: chr22:23,614,372**

**ABL1 breakpoint: chr9:133,729,794**

Supplementary Figure 1

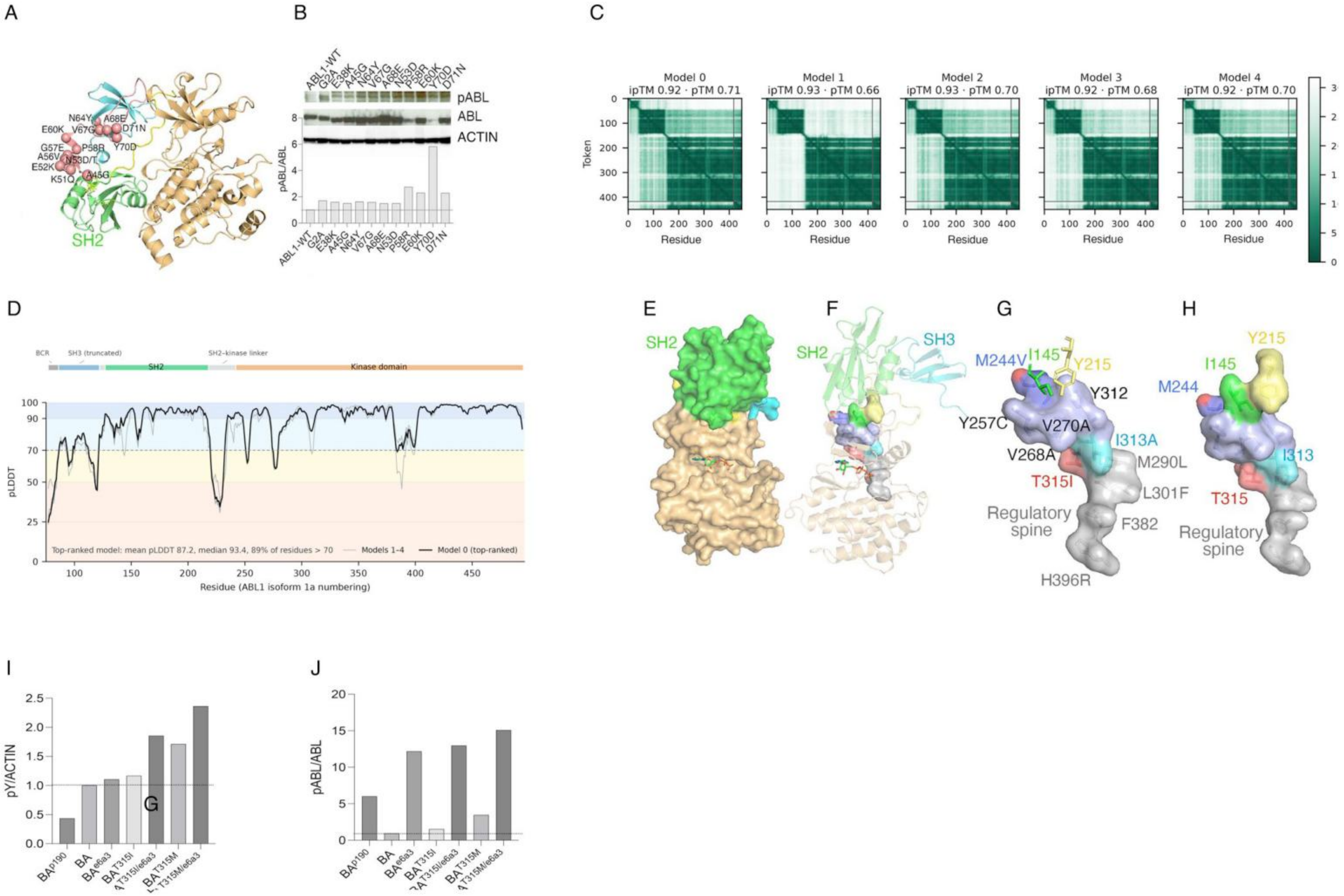


Supplementary Figure 2

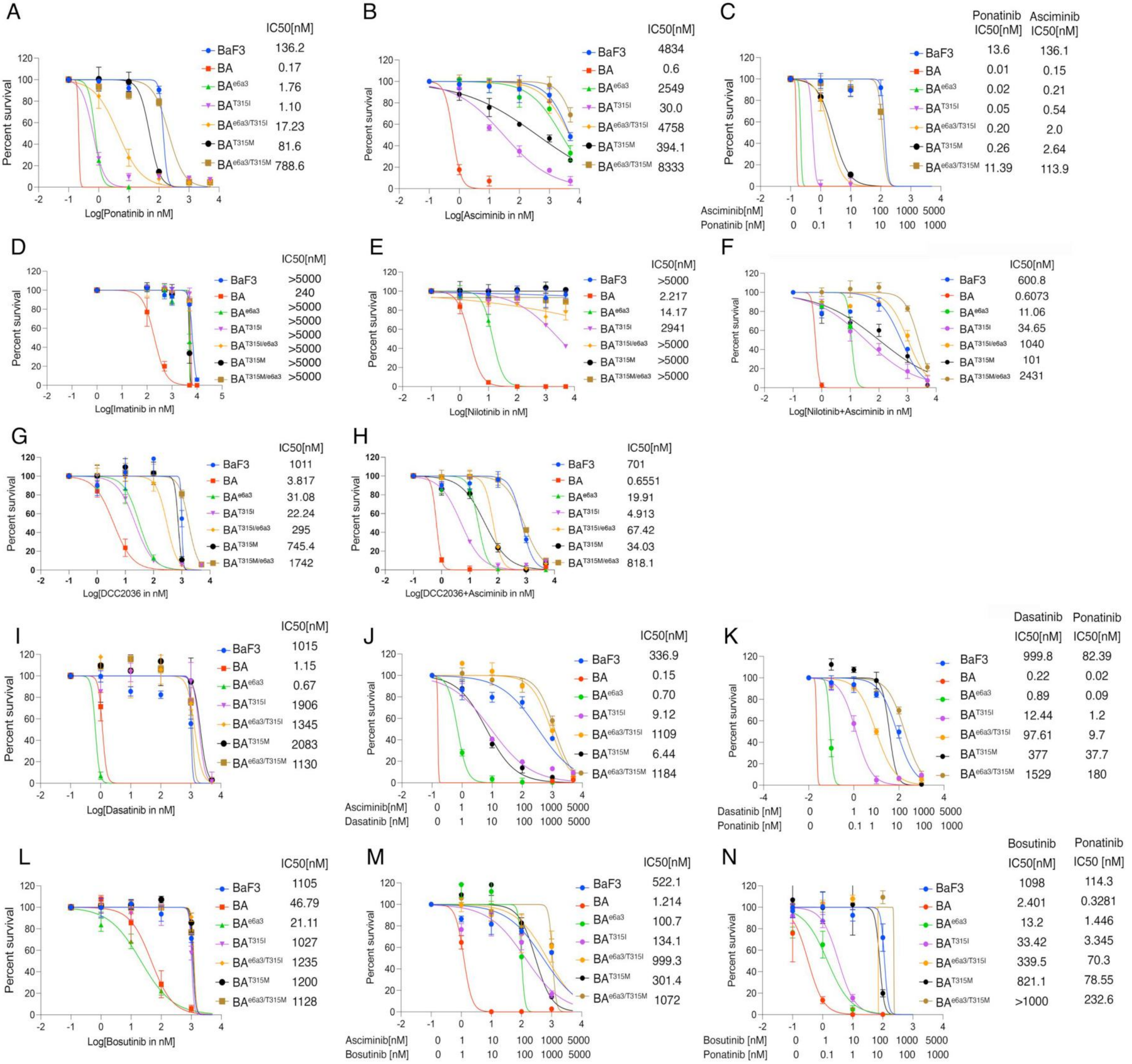


Supplementary Figure 3

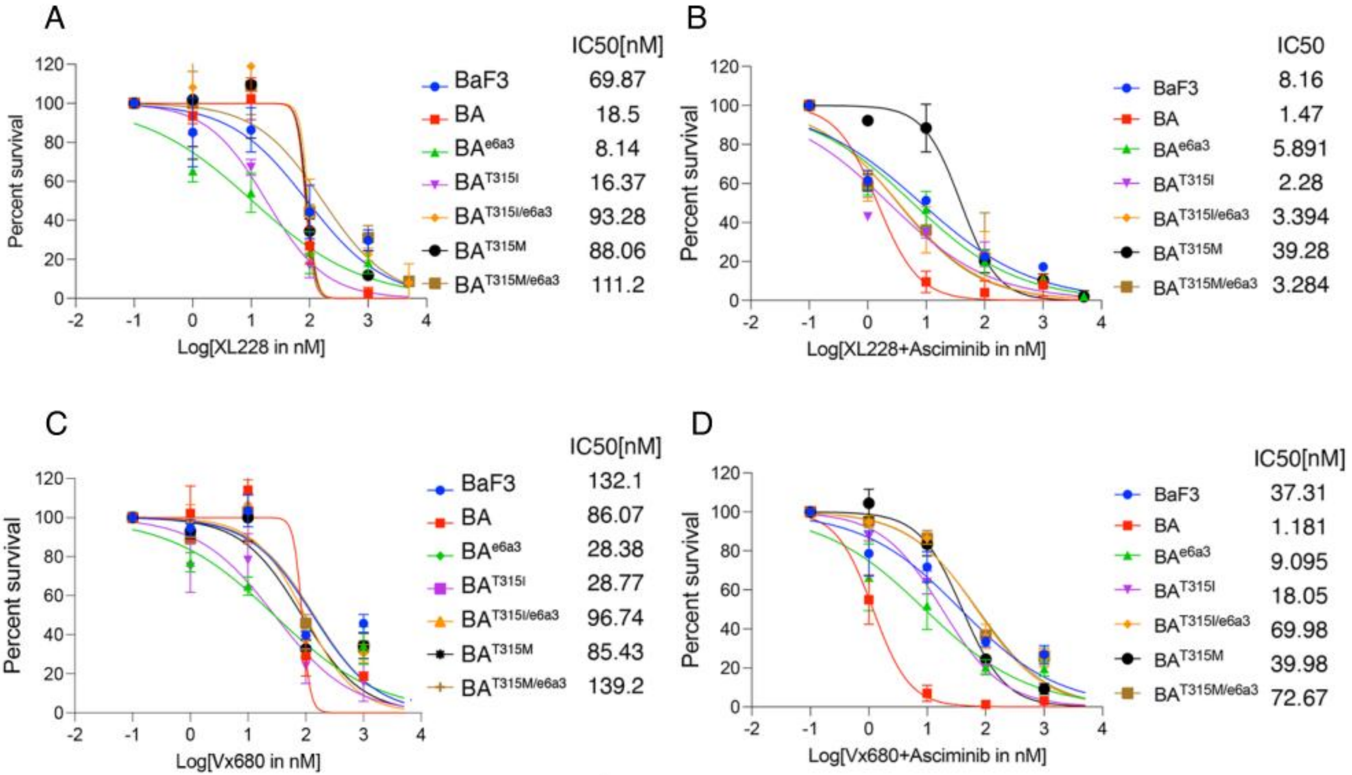


Supplementary Figure 4

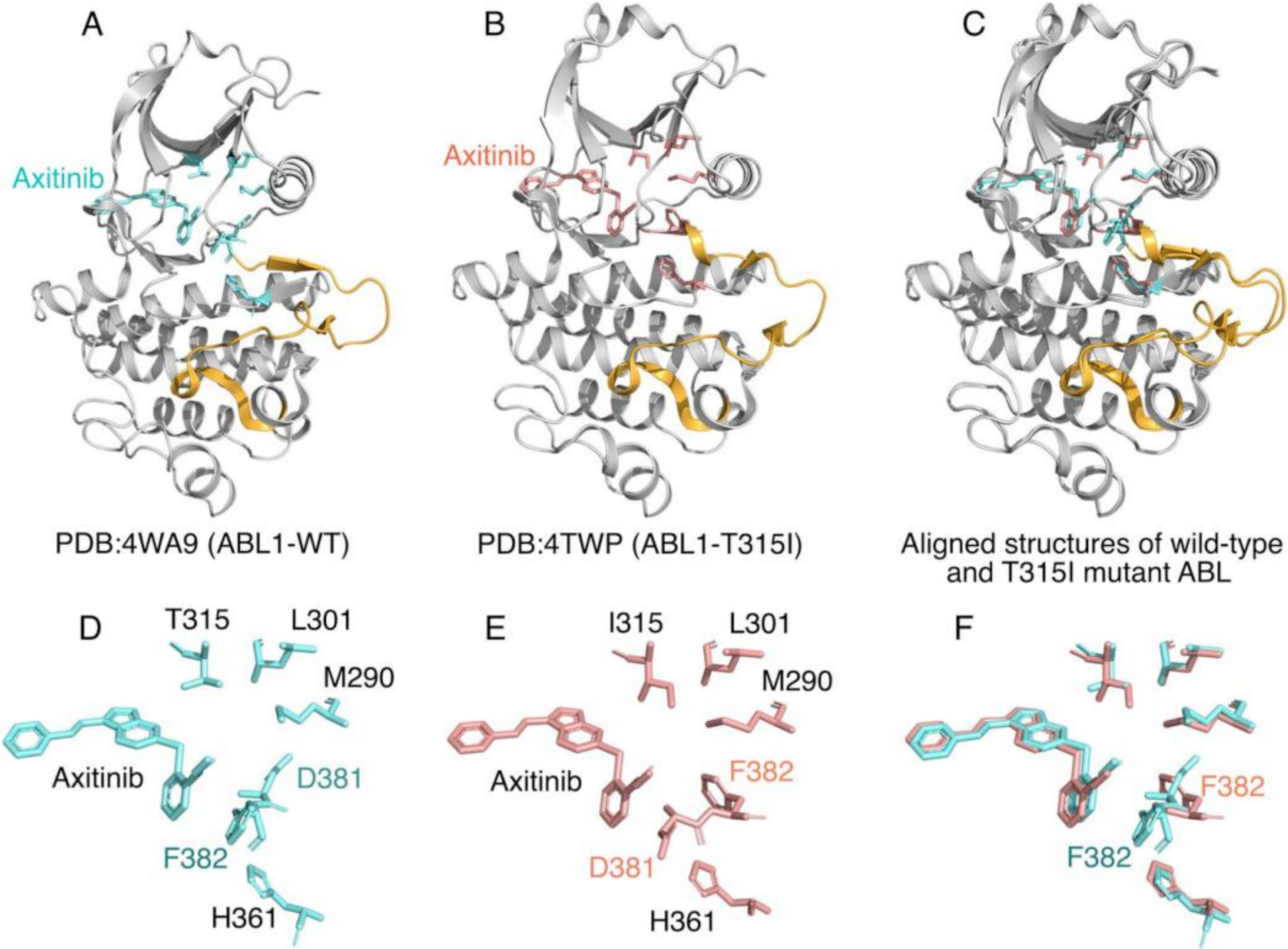


Supplementary Figure 5

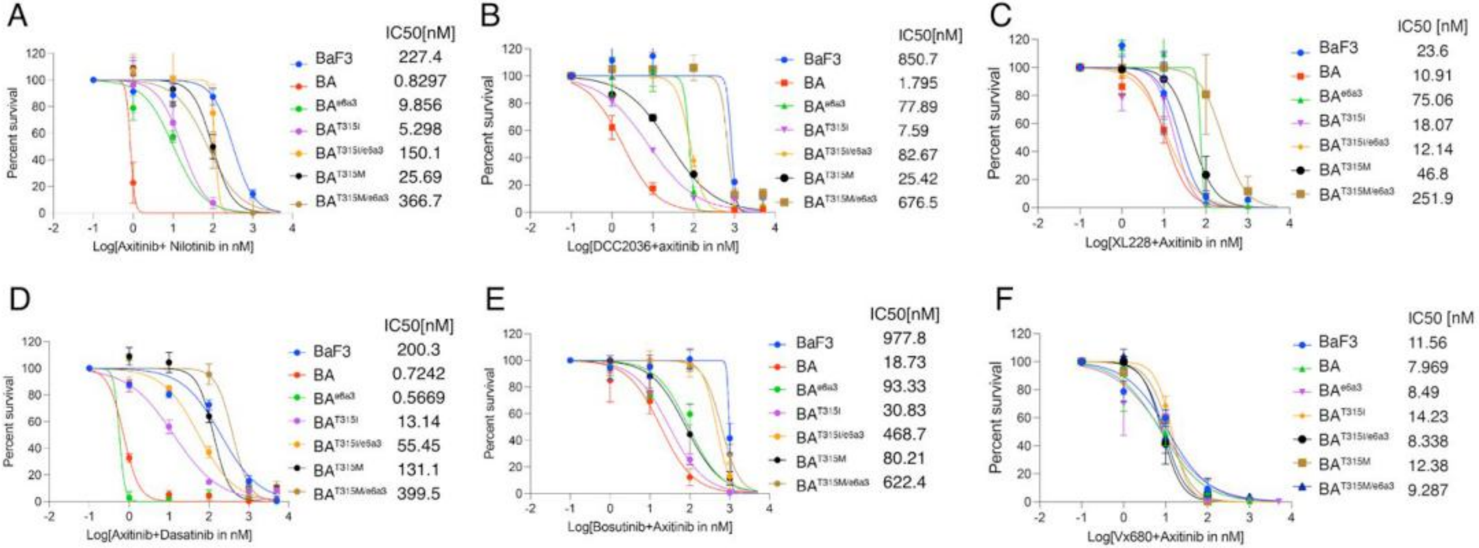


Supplementary Figure 6

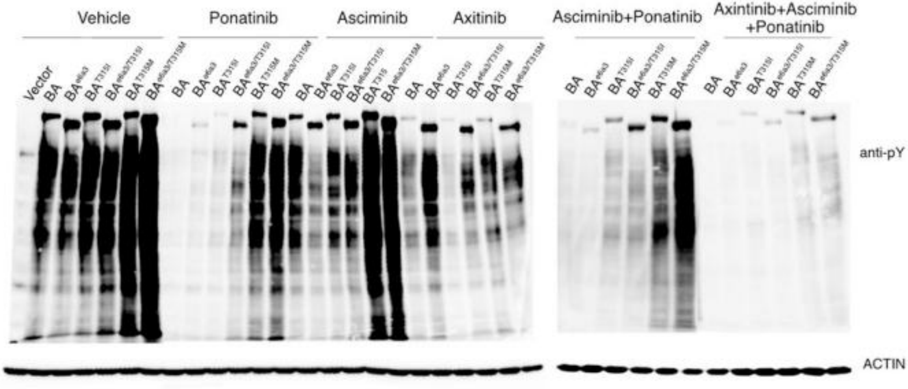


Supplementary Figure 7

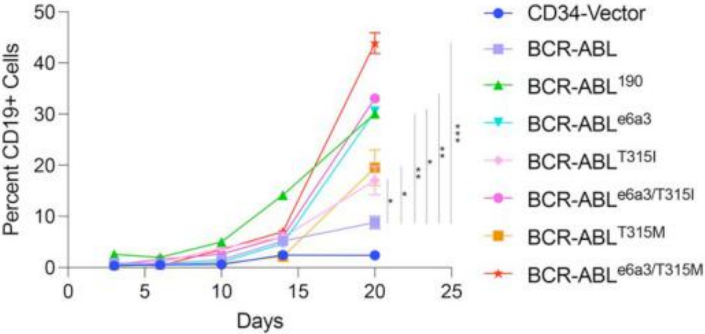


Supplementary Figure 8

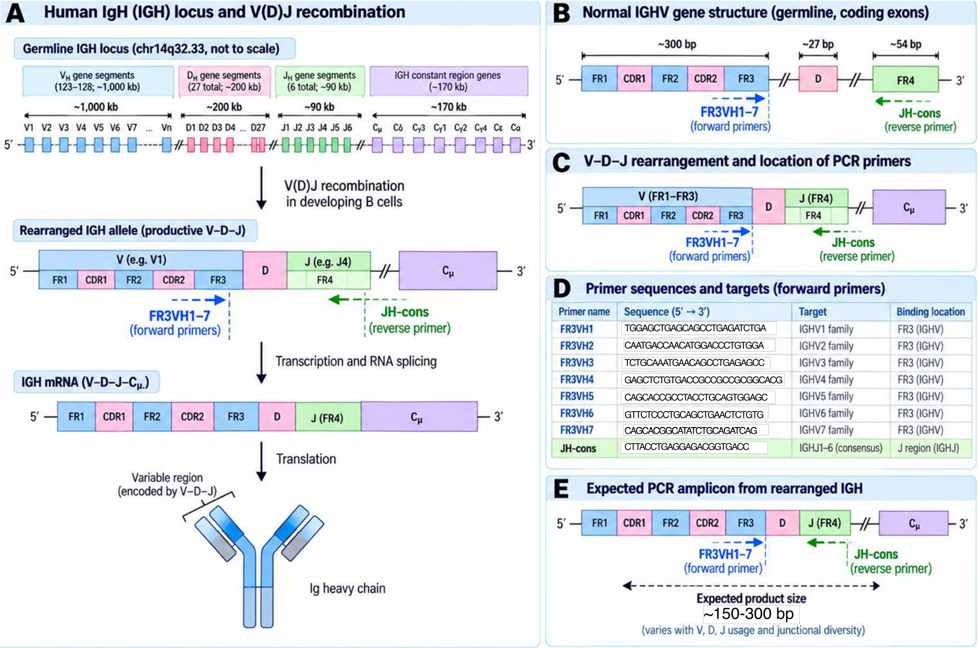


**D Primer sequences and targets (forward primers)**

| Primer name | Sequence (5′ → 3′) | Target | Binding location |
| --- | --- | --- | --- |
| **FR3VH1** | TGGAGCTGAGCAGCCTGAGATCTGA | IGHV1 family | FR3 (IGHV) |
| **FR3VH2** | CAATGACCAACATGGACCCTGTGGA | IGHV2 family | FR3 (IGHV) |
| **FR3VH3** | TCTGCAAATGAACAGCCTGAGAGCC | IGHV3 family | FR3 (IGHV) |
| **FR3VH4** | GAGCTCTGTGACCGCCGCCGCGGCACG | IGHV4 family | FR3 (IGHV) |
| **FR3VH5** | CAGCACCGCCTACCTGCAGTGGAGC | IGHV5 family | FR3 (IGHV) |
| **FR3VH6** | GTTCTCCCTGCAGCTGAACTCTGTG | IGHV6 family | FR3 (IGHV) |
| **FR3VH7** | CAGCACGGCATATCTGCAGATCAG | IGHV7 family | FR3 (IGHV) |
| **JH-cons** | CTTACCTGAGGAGACGGTGACC | IGHJ1–6 (consensus) | J region (IGHJ) |



Supplementary Figure 9

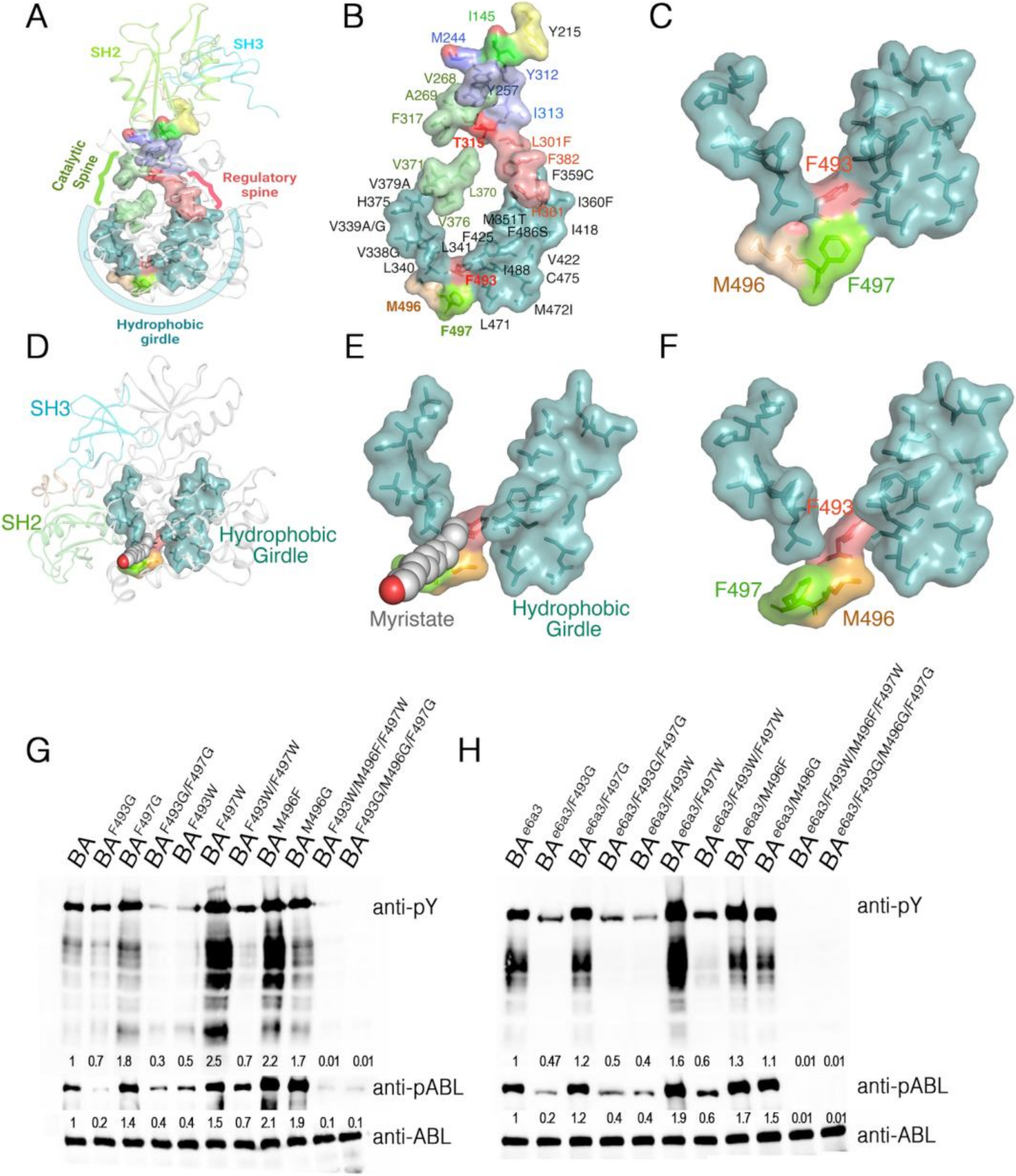


Supplementary Figure 10

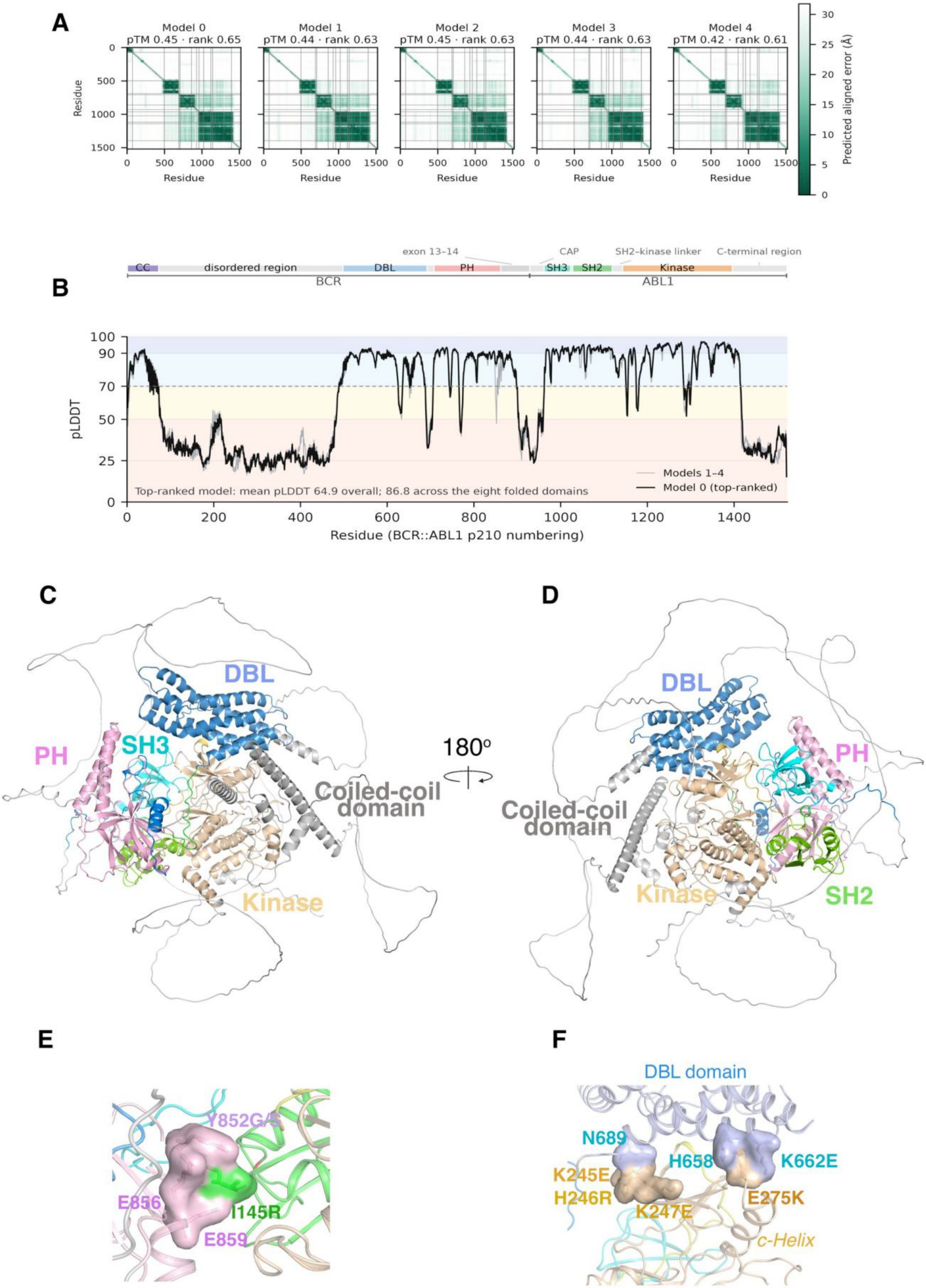


Supplementary Fig 11

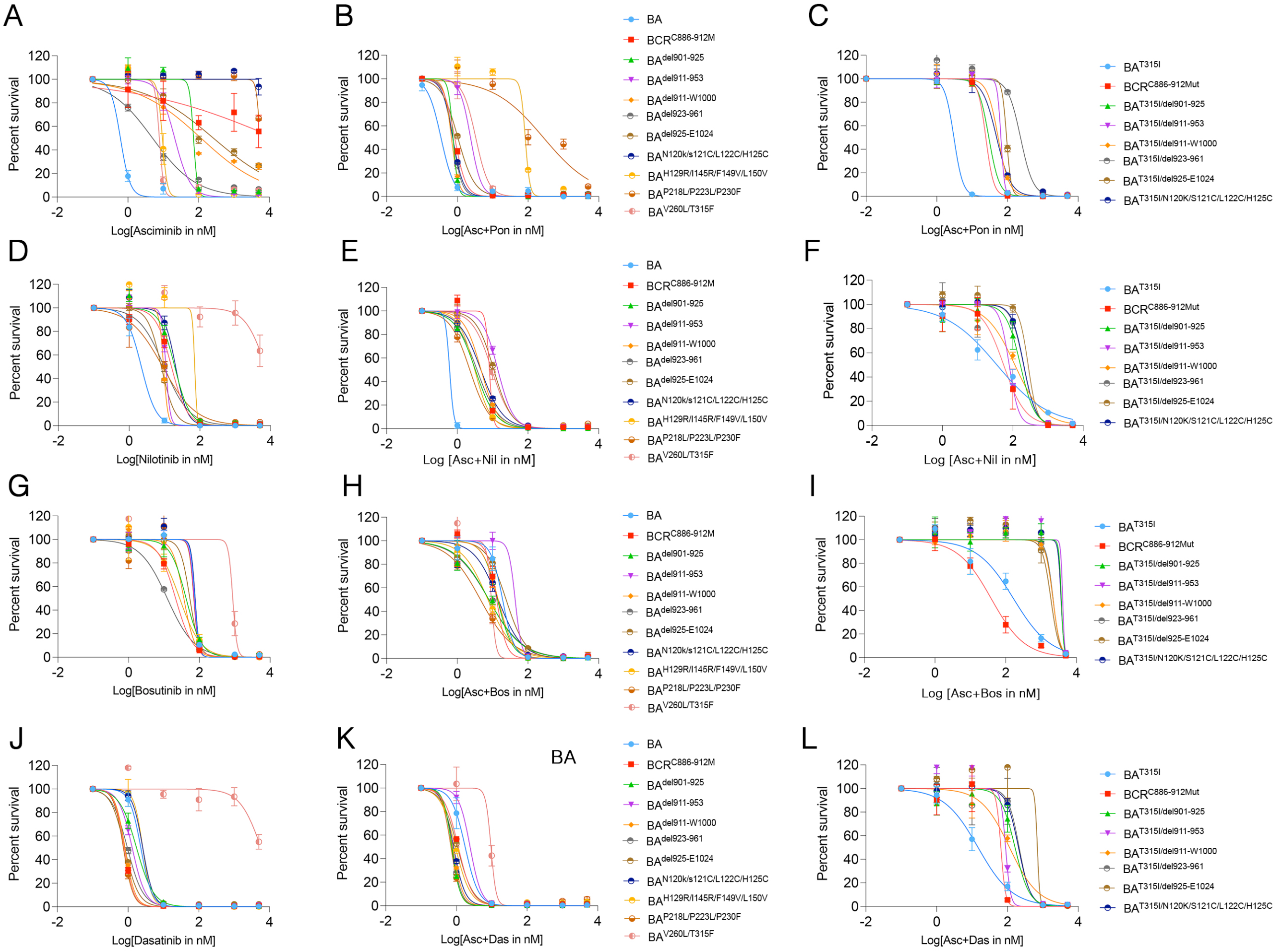


**M**

BCR::ABL

| IC50 values [nM] | | | | | | | | | |
| --- | --- | --- | --- | --- | --- | --- | --- | --- | --- |
| | Ponatinib | Asciminib | Nilotinib | Dasatinib | Bosutinib | Asc+Pon | Asc+Nil | Asc+Das | Asc+Bos |
| BA | 0.22 | 0.614 | 2.22 | 2.29 | 46.8 | 0.34 | 0.61 | 1.77 | 19.2 |
| $BCR^{C886-912Mut}$ | 1.4 | >5000 | 15.8 | 0.78 | 21.3 | 0.84 | 8.11 | 1.13 | 13 |
| $BA^{del901-925}$ | 1.95 | 71.69 | 19.5 | 1.74 | 42.3 | 0.76 | 3.24 | 0.74 | 7.84 |
| $BA^{del911-953}$ | 1.62 | 21.11 | 11 | 1.31 | 71.1 | 2.36 | 14.1 | 2.44 | 43.5 |
| $BA^{del911-W1000}$ | 0.74 | 117.1 | 9.4 | 0.82 | 36.5 | 0.68 | 4.71 | 0.78 | 14.4 |
| $BA^{del923-961}$ | 0.93 | 4.986 | 9.76 | 0.96 | 12.4 | 0.74 | 3.61 | 0.75 | 7.78 |
| $BA^{del925-E1024}$ | 0.99 | 262.9 | 8.15 | 0.8 | 53.9 | 1.03 | 10.8 | 1.06 | 24.1 |
| $BA^{N120k/s121C/L122C/H125C}$ | 2.68 | >5000 | 20.7 | 2.6 | 76.1 | 0.74 | 4.66 | 0.83 | 14.4 |
| $BA^{H129R/I145R/F149V/L150V}$ | 1.59 | 9.436 | 71.5 | 2.6 | 27.8 | 83.2 | 3.13 | 0.94 | 7.37 |
| $BA^{P218L/P223L/P230F}$ | 0.98 | 5427 | 8.87 | 0.74 | 69.5 | 273 | 2.26 | 0.7 | 4.53 |
| $BA^{V260L/T315F}$ | 16.9 | 7.762 | 7279 | 5803 | 882 | 3.32 | 9.48 | 9.5 | 9.24 |

**N**

$BCR::ABL^{T315I}$

| IC50 values [nM] | | | | |
| --- | --- | --- | --- | --- |
| | Asc+Pon | Asc+Nil | Asc+Das | Asc+Bos |
| $BA^{T315I}$ | 3.049 | 30.87 | 11.78 | 166.2 |
| $BCR^{C886-912Mut}$ | 24.38 | 70.11 | 65.21 | 38.95 |
| $BA^{T315I/del901-925}$ | 29.76 | 183.5 | 163.7 | 3736 |
| $BA^{T315I/del911-953}$ | 65.35 | 90.5 | 88.65 | 4075 |
| $BA^{T315I/del911-W1000}$ | 54.63 | 116.2 | 114.3 | 2159 |
| $BA^{T315I/del923-961}$ | 234 | 216.3 | 214.9 | 2184 |
| $BA^{T315I/del925-E1024}$ | 94.48 | 711.2 | 698.8 | 1887 |
| $BA^{T315I/N120K/S121C/L122C/H125C}$ | 49.36 | 210.6 | 204.5 | 3658 |

Supplementary Figure 12

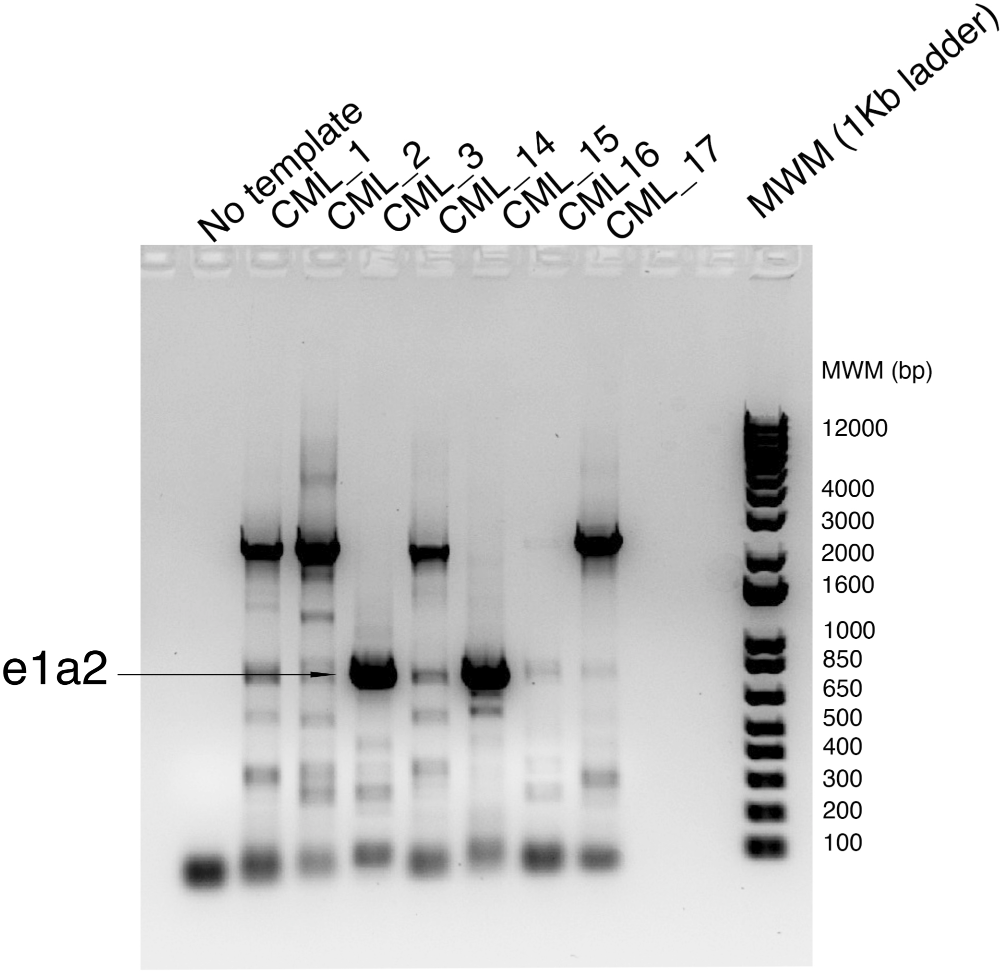


Supplementary Figure 13

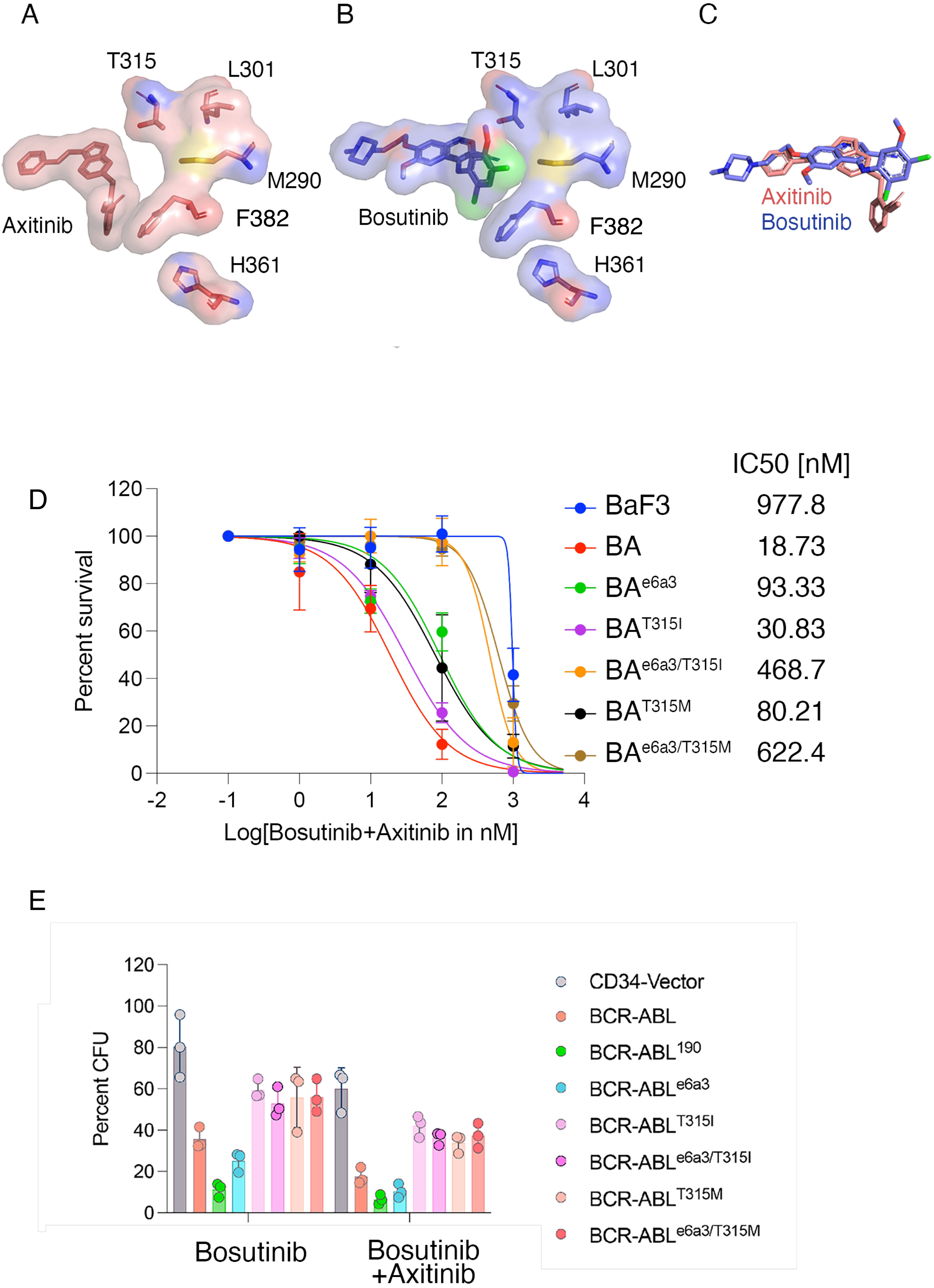


Supplementary Figure 14
