## Supplementary ymaterials and methods for "BCR Mutation Mediates Resistance to Asciminib in BCR::ABL1-positive Leukemia"

**Supplementary materials**

**Supplementary Methods:**

***BCR::ABL1 quantitative RT-PCR for e13a2 and e14a*2 transcripts.**

The clinically validated QuantideX qPCR BCR-ABL IS (Asuragen, Texas) is an FDA cleared assay to quantify BCR::ABL1 e13a2 and e14a2 transcript on the international scale with deep clinical sensitivity of 0.002% IS (MR4.7).

***Targeted RNA sequencing assay***

The Oncomine Myeloid Assay GX v2 Assay (Thermo Fisher scientific, Massachusetts) is a clinically validated ultrarapid next generation sequencing tumor profiling test (https://doi.org/10.1182/blood-2024-208059) investigating specific single nucleotide variants, insertions/deletions and gene fusions in genomic DNA and RNA using an Ion Torrent Integrated Sequencer, as per manufacturer instructions.

The Archer FusionPlex assay with custom primers (IDT, Iowa) is a clinically validated targeted anchored multiplex based RNA sequencing assay to detect gene fusions in hematological and solid tumor malignancies^1^.

***Targeted DNA sequencing assay***

The Rapid Heme Panel v3 (RHPv3) assay is a clinically validated next generation sequencing assay targeting regions in 88 genes that are recurrently mutated in myeloid neoplasms and in lymphoid neoplasms with a common leukemic presentation.   The assay investigates DNA from fresh peripheral blood or bone marrow which enrichment using NEBNext Direct (New England Biolabs, Massachusetts) with custom made baits with dual indices and unique molecular identifiers (UMIs). The library undergoes massively parallel sequencing on a NextSeq 550Dx (150 base pair paired-end sequencing, Illumina, San Diego, CA). The bioinformatic pipeline integrates several publicly available and internally designed modules.

***Nanopore targeted sequencing of BCR and ABL1***

To assess the presence of the breakpoint in the genomic DNA, two independent long-range PCR reactions were performed using two different sets of custom forward and reverse primers spanning the exon 5 of the *BCR* gene to exon 4 of *ABL1.* PCR reactions were conducted as described in the PCR Protocol for LongAmp Hot Start Taq DNA Polymerase (NEB, Cat. No. M0534) following manufacturer’s instructions (1^st^ set of primers, forward primer sequence: ATGCCTTGATGCCGTTCAGA; reverse primer sequence: CTCGTACACCTCCCCGTACT; 2^nd^ set of primers, forward primer sequence: ACCATTTCAGCGAATGGGGT; reverse primer sequence: CTTCAAGGTCTTCACGGCCA). PCR products were purified using QIAquick PCR Purification Kit for PCR Cleanup (Qiagen, Cat. No. 28106) and quality control of the PCR product was conducted by checking DNA amount using high sensitivity dsDNA qubit kit (Cat. No. Q33231) and DNA size using TapeStation (Cat. No. 5067-5366). Then, both products followed library preparation according to the Oxford Nanopore Technologies (ONT) ligation sequencing kit (Cat. No. SQK-LSK114). Once prepared, DNA libraries were loaded onto two independent flongle flow cells and sequenced for 24 hours with active base-calling (Cat. No. FLO-FLG114). All sample preparation and sequencing methods were conducted according to ONT manufacturer’s instructions.

Bam files were inspected for reads spanning a BCR–ABL1 junction. In both independent PCR products, reads mapped to a junction between BCR chr22:g.23614372 and ABL1 chr9:g.133729794 (GRCh37/hg19), corresponding to the e6a3 isoform. To identify the genomic breakpoints of both BCR::ABL1 isoforms (e13a2 and e6a3), nanopore-based adaptive sampling was performed. In brief, diagnosis and relapse specimens were subjected to library preparation in a multiplexed format, using the Native Barcoding Kit 96 v14 (SQK.NBD.114.96), according to manufacturer's instructions. The library containing the multiplexed specimens was loaded on a PromethION flow cell (FLO-PRO114). Adaptive sampling was performed using a panel of 264 Acute Leukemia-related genes, including *BCR* and *ABL1.*

Reads were aligned to GRCh37/hg19 and inspected in IGV to identify junction-spanning reads. The e13a2 breakpoints were chr22:g.23,632,470 (BCR intron 13) and chr9:g.133,635,734 (ABL1 intron 1), in the diagnostic and relapse specimens. The e6a3 breakpoints were chr22:g.23,614,372 (BCR intron 6) and chr9:g.133,729,794 (ABL1 intron 2), in the relapse specimen and absent from the diagnostic specimen. All coordinates refer to GRCh37/hg19.

***Chromosomal microarray***

Chromosomal microarray analysis is a clinically validated assay performed on DNA extracted from bone marrow using the Applied BiosystemsTM CytoScanTM HD Accel assay, a high density, whole genome microarray with 2,772,571 probes. The array consists of 2,029,441 non-polymorphic regions and 743,130 single-nucleotide polymorphisms (SNPs), with an average genome-wide spacing of 1.1 kb. Chromosome Analysis SuiteTM software was used to compare, in silico, the hybridization pattern of a patient specimen against a pooled reference sample set.

***IGH clonality testing***

This clinically validated DNA assay consists of a polymerase chain reaction technique using primers conjugated with fluorescent dyes that hybridize to conserved framework (regions 1,2 and 3) and joining regions of the immunoglobulin heavy chain gene (InVivoScribe Technologies, BIOMED, San Diego, CA). The PCR products are then analyzed by capillary gel electrophoresis.

***Plasmids and inhibitors***

Retroviral plasmids expressing oncogenic kinases (BCR::ABL1, BCR::ABL1 p.T315I) were described earlier^2-4^. Plasmids BCR::ABL1e6a3 and BCR::ABL1e6a3/T315I were built with the Q5 mutagenesis kit from New England Biolabs (NEB) according to manufacturer’s instruction using the primers e6a3FP (5’- GTGAAAAGCTCCGGGTCTTAGG-3’) and e6a3RP (5’-TTTCCAGAGAGTTCTTGGTCGTTGG-3’). Mutations in the hydrophobic girdle (F493G/W, F497G/W, F493G/F497G, F493W/F497W, M496G/F, F493G/M496G/F497G, and F493W/M496F/F497W) were generated using synthetic gBlocks gene fragments synthesized by Integrated DNA Technologies (IDT). These fragments were subsequently cloned into BCR::ABL1 using the ZraI and SphI restriction sites. Similarly, deletion mutants involving exons 13 and 14, the CAP domain, SH3 domain, and SH3–SH2 linker, as well as point mutations within exons 13 and 14, CAP, SH3 SH2 and SH2_kinase domain linker were generated using IDT-synthesized gBlocks and cloned into BCR::ABL1 at the HindIII and Acc65I restriction sites. All final constructs were verified by DNA sequencing. Kinase inhibitors including imatinib, nilotinib, dasatinib, ponatinib, bosutinib, asciminib, rebastinib, VX680, XL228, and axitinib were purchased from AdooQ Biosciences.

***Cell Lines***

BaF3, an IL3-dependent hematopoietic pro-B cell line, was transduced for stable expression of BCR::ABL1 mutants. Retroviral production and transduction were performed as using HEK293T cells as described^2-5^. BAF3 Cells were grown in RPMI supplemented with 10% FCS, with or without 10 ng/ml mouse IL3, while HEK293T cells were grown in DMEM supplemented with 10% FCS as described^2-5^.

***Cell-viability and western-blotting assays***

Sensitivity to kinase inhibitors was determined by dose-escalation cell proliferation assays using BaF3 expressing *BCR::ABL1* or its variants. Ten thousand IL3-independent BaF3 cells stably expressing *BCR::ABL1* or its variants were plated in triplicate in 96-well plates in 0.1 ml RPMI medium containing 10% FCS with varying inhibitor concentrations. After 72 hours, cell viability was assessed using WST-1 reagent (Takara Bio Inc, USA). Absorbance, A450 nm, was averaged and plotted against inhibitor concentration as a best-fit sigmoidal curve, using the Prism (GraphPad). The concentration resulting in 50% maximal inhibition was reported as the cellular IC50. We define resistance as an increase in the IC50 for a BCR::ABL1 variant based on *in vitro* drug sensitivities. This biochemical resistance may not translate into clinical resistance but serves as a guidepost for interpreting clinical behavior.

Combination index (CI) at IC50 was calculated using the formula as described earlier^4,6^, combination index CI= (D1)c /(D1)a + (D2)c/(D2)a. where (D1)a and (D2)a represent the concentrations of each drug alone at IC50, while (D1)c and (D2)c are the concentrations of the drugs in combination at IC50. CI < 1, CI= 1 and CI > 1 indicated synergism, additivity, and antagonism, respectively. Four to six million cells were suspended in lysis buffer followed by three short bursts of sonication. The composition of the lysis buffer has been described previously^3,7^. Cell lysates were separated by 10% SDS-PAGE, transferred onto supported nitrocellulose membranes (Bio-Rad), and probed with antibodies against phosphotyrosine (Santa Cruz Biotechnology), phospho-ABL1, total ABL1, pSTAT5, pERK1/2, and pCRKL1, (Cell Signaling Technology). All primary antibodies were used at the dilutions recommended by the manufacturers. Anti-mouse or anti-rabbit IgG HRP conjugate secondary antibodies (GE Healthcare) were used at a 1:5000 dilution. HRP-conjugated β-actin antibody (13E5, #5125; Cell Signaling Technology) was used as a loading control. Immunoblots were developed using SuperSignal West Dura Extended Duration Substrate (Thermo Scientific) and imaged using a ChemiDoc Touch Imaging System (Bio-Rad). All Western blot experiments were performed as described earlier^2-5^.

***Structure prediction using AlphaFold 3***

Structural prediction of ABL1 e6a3 was performed using AlphaFold 3 with default neural network weights and databases, following the standard pipeline as described earlier^7^. The highest-ranked model was selected based on global predicted local distance difference test (pLDDT) and predicted aligned error (PAE). Multiple-sequence alignments were generated automatically from UniRef90, MGnify, and environmental sequence databases using the default AlphaFold pipeline. No manual curation of MSA depth was performed. The top-ranked model was used for downstream evaluation. Disordered or low-confidence regions (pLDDT < 50) were retained but interpreted cautiously. Molecular graphics and visualization was made with PyMOL.

***CFU analysis and ex vivo expansion of CD34 cells expressing BCR::ABL1 variants.*** Human CD34+ cells were isolated from normal cord blood using magnetic beads, as previously described^5^. One million CD34+ cells were cultured in StemSpan SFEM (STEMCELL Technologies) supplemented with 100 ng/mL each of stem cell factor (SCF), FLT3 ligand (FLT3LG), thrombopoietin (TPO), and granulocyte-macrophage colony-stimulating factor (GM-CSF), and 10 ng/mL each of IL-3 and IL-6. After 24 hours, cells were transduced with retroviruses expressing BCR::ABL1 variants along with GFP. Following 48 hours of culture, GFP-positive cells were isolated by fluorescence-activated cell sorting (FACS). For colony-forming unit (CFU) assays, 1,000 GFP-positive CD34+ cells were plated in MethoCult medium (STEMCELL Technologies) in triplicate, with or without kinase inhibitors, either alone or in combination. Colonies were counted on day 14 and expressed as a percentage of vehicle-treated controls (set at 100%). For ex vivo expansion and differentiation studies, 1,000–5,000 GFP-positive CD34+ cells were cultured in liquid StemSpan SFEM supplemented with the cytokines described above for two weeks. Cells were analyzed weekly by flow cytometry to assess CD19 expression and determine the effects of individual BCR::ABL1 variants on cellular differentiation. Flow cytometry data were analyzed using FlowJo software.

***Saturation mutagenesis and resistance screening***

Random mutagenesis of BCR::ABL1 was performed using DNA repair-deficient XL1-Red E. coli as previously described^2,5,8^. The mutagenized BCR::ABL1 library was introduced into BaF3 cells by retroviral transduction. Following transduction, cells were cultured in the absence of IL-3 for 3 days to select for BCR::ABL1-dependent, factor-independent growth before initiation of drug-resistance screening. For each treatment condition, 20 × 10⁶ factor-independent cells were harvested by centrifugation, the culture medium was completely aspirated, and the cell pellet was resuspended in 500 µL of 1× RPMI-1640. The concentrated cell suspension was then incorporated into 50 mL of 1× semisolid methylcellulose medium (preparation described below) and mixed thoroughly to ensure uniform cell distribution while minimizing bubble formation. The indicated drugs were added at their respective final concentrations, and the cell-containing methylcellulose medium was dispensed into 6-well plates at 4 mL per well. Each treatment condition was distributed across two 6-well plates (approximately 1.6 × 10⁶ cells/well) and incubated for 1 week at 37°C in a humidified atmosphere containing 5% CO₂ to allow the emergence of drug-resistant colonies. After 1 week of drug selection, resistant colonies were counted and individually transferred to 6-well plates for expansion and genomic DNA isolation. The integrated BCR::ABL1 sequence was amplified by PCR using primers described below followed with gel purification and Sanger sequencing to identify resistance-associated mutations. The ABL1 kinase domain was amplified with BCRFP1, located in BCR exon 13, and ABLRP1, located near the 5′ end of ABL1 exon 11, generating a product of approximately 1.7 kb. The BCR-derived portion of the fusion was covered by three overlapping amplicons: BCR26FP1 with BCR26RP6, spanning the BCR start codon to the middle of exon 1 (976 bp); BCR26FP3 with e6a3RP (951 bp); and BCR26FP5 with ABLSH226RP1, extending from BCR exon 6 into ABL1 exon 3 (1,289 bp). In the presence of the e6a3 translocation, the third amplicon is reduced to approximately 250 bp. All products were sequenced bidirectionally using forward and reverse primers spaced at approximately 500-bp intervals along the BCR::ABL1 coding sequence, giving overlapping coverage across its full length. Primer sequences are listed below.

***Preparation of 1× semisolid methylcellulose medium***

The 1× semisolid culture medium was prepared immediately before use by mixing equal volumes of separately prepared 2× RPMI-FBS (40%) and 2× methylcellulose stocks. To prepare 250 mL of 2× RPMI-FBS (2× R40), 5.15 g of RPMI-1640 powder and 1 g of NaHCO₃ were dissolved in MQ water with continuous stirring, and the pH was adjusted to 7.4 with HCl. Then 100 mL of FBS and 5 mL of penicillin-streptomycin-glutamine (PSG) were added, the preparation was brought to a final volume of 250 mL with MQ water, and it was filter sterilized. The 2× methylcellulose stock was prepared separately at 2% (w/v) using methylcellulose with a viscosity of 1500 cP. Briefly, 2 g of methylcellulose powder was placed in a dry glass bottle containing a magnetic stir bar, and 100 mL of MQ water was placed in a separate bottle. The methylcellulose and water were autoclaved separately. After autoclaving, the sterile water was aseptically transferred to the methylcellulose-containing bottle and stirred for approximately 1 h at room temperature. The preparation was subsequently transferred to 4°C and continuously stirred for 2-3 days until the methylcellulose was completely hydrated and homogeneous. The resulting 2% methylcellulose stock was stored at 4°C until use. Immediately before selection, 25 mL of 2× R40 was thoroughly mixed with 25 mL of 2% methylcellulose. Mixing the two stocks at a 1:1 ratio generates 1× semisolid culture medium containing 1× RPMI-1640, 20% FBS, and 1% methylcellulose. Cells and drugs were added to 50 mL of 1× medium and plated in two six-well plates (~4 mL per well).

| Primers | Sequences |
| --- | --- |
| ABLSH226RP1 | GGACACAGGCCCATGGTACC |
| BASEQP1 | GAACCTGAGAGCCAGAAGC |
| BASEQP2 | CCGAGCGTCCGCGTCGCGCC |
| BASEQP3 | GAGTACCAGCCCTACCAGAG |
| BASEQP4 | CTCAGTTTGCAGAAATCTCC |
| BASEQP5 | GGTTCATCATCATTCAACGG |
| BASEQP6 | CTGCAGAGCACAGAGACACC |
| BASEQP26D | TGAAGATCAAGATCTCCCAG |
| BASEQP26E | GACTGGCGTGATGTAGTTGC |
| BCRFP1 | CTGCAGATGCTGACCAACTC |
| BCRFP2 | TCCACAGCATTCCGCTGACC |
| BCRFP3 | GGAAATGGCTGAGAAGTGCTG |
| ABLRP1 | TTGGAGTGAGGCATCTCAGG |
| ABLRP2 | TGCTCTGCAGCTCTCCTGGAGG |
| ABLRP3 | TCAAGGTCTTCACGGCCACC |
| ABLRP4 | GTTTGGGCTTCACACCATTCC |
| ABLRP5 | CTCAGCGAGATGGACCTCTGG |
| BCR26FP1 | GGTGGACCATGGTGGACCCGG |
| BCR26FP5 | CTGAGAAGTGCTGTCAGGCC |
| BCR26FP6 | ATGAACTGGAGGCAGTGCCC |
| BCR26RP6 | CTCCGCAATCCTCAAAACTCC |
| BCR26FP3 | GCGGAGGCGGCTATACCCCGG |
| e6a3RP | TTTCCAGAGAGTTCTTGGTCGTTGG |

**V(D)J recombination PCR**

Genomic DNA was isolated with the QIAamp DNA Mini Kit (Qiagen) from the AML cell lines MOLM-13 and MV4-11, from the BCR::ABL1-positive human B-ALL cell line SD-1, from peripheral blood B cells, and from CD34⁺ cells expressing the BCR::ABL1 variants after 2 weeks of culture. Rearrangement of the immunoglobulin heavy-chain locus was assessed by PCR using 50 ng of genomic DNA with seven framework region 3 (FR3) forward primers, one for each VH family, together with a single consensus JH reverse primer^9^. Because the intervening germline sequences are removed during V(D)J recombination, the FR3-specific forward primers and JH consensus reverse primer preferentially amplify rearranged immunoglobulin heavy-chain (IGH) alleles, in which the VH framework region 3 (FR3) is positioned upstream of the CDR3 junction and JH segment (Supplementary Fig. 9A–C). The expected amplicon size ranges from approximately 150 to 300 bp, depending on VH, DH, and JH segment usage and junctional diversity (Supplementary Fig. 9E). Consistent with this prediction, PCR amplification yielded products of approximately 200–250 bp in the analyzed samples (Fig. 3C). Primer sequences are described below.

| **Primers** | **Sequences** |
| --- | --- |
| FR3VH1 | TGGAGCTGAGCAGCCTGAGATCTGA |
| FR3VH2 | CAATGACCAACATGGACCCTGTGGA |
| FR3VH3 | TCTGCAAATGAACAGCCTGAGAGCC |
| FR3VH4 | GAGCTCTGTGACCGCCGCCGCGGCACG |
| FR3VH5 | CAGCACCGCCTACCTGCAGTGGAGC |
| FR3VH6 | GTTCTCCCTGCAGCTGAACTCTGTG |
| FR3VH7 | CAGCACGGCATATCTGCAGATCAG |
| JH-common primer | CTTACCTGAGGAGACGGTGACC |

### **RT-PCR and detection of BCR::ABL1 mutations in patient samples**

Total RNA (1 µg) isolated from patient samples was reverse-transcribed into complementary DNA (cDNA) using a Thermo Scientific cDNA synthesis kit according to the manufacturer’s instructions. Subsequently, 50–100 ng of cDNA was used for PCR amplification of different regions of BCR::ABL1 using the primers described above. The e6a3 transcript was detected using the BCR26FP5 and ABLSH226RP1 primer pair. The BCR26FP3 and ABLSH226RP1 primer pair was used to distinguish BCR::ABL1 transcript variants based on amplicon size, yielding an approximately 700-bp product for the e1a2 (p190) transcript and a larger product (approximately 2,132 bp) for the e13a2/e14a2 variants.

**Statistical analysis**

Statistical analyses were performed using GraphPad Prism version 9.0 (GraphPad Software). Statistical significance was determined using a two-tailed, unpaired Student’s t-test. A P value of less than 0.05 was considered statistically significant. Statistical significance is indicated as follows: ns, not significant; *P ≤ 0.05; **P ≤ 0.01; ***P ≤ 0.001; and ****P ≤ 0.0001. Unless otherwise indicated, data are presented as the mean ± standard deviation (SD) of three technical replicates.

**Mutation nomenclature and numbering.**

Single amino acid substitutions are named following HGVS recommendations (e.g., p.T315I). For constructs carrying multiple substitutions, a simplified notation without repeated “p.” prefixes is used for clarity. ABL1 residues are numbered according to the ABL1 isoform 1a reference sequence (NM_005157; NP_005148); the equivalent residue in isoform 1b (NM_007313; NP_009297) is offset by 19 residues (e.g., p.Y393 in isoform 1a corresponds to p.Y412 in isoform 1b). BCR residues are numbered according to full-length *BCR::ABL1.*

**Ethics.**

This study was conducted under institutional review board approval for the use of de-identified excess nucleic acid material.

**Supplementary Results:**

**AlphaFold 3 predicts deletion of CAP and truncation of SH3 would destabilize the ABL autoinhibited state.**

We previously identified multiple imatinib-resistant mutations clustered within the CAP region (E38–E60) and SH3 domain (N64–D71), both encoded by ABL1 exon 2 (**Supplementary Fig. 2A**)**.** Expression of these imatinib-resistant variants increased ABL1 autophosphorylation, indicating that substitutions within these regulatory regions disrupt kinase autoinhibition and promote activation (**Supplementary Fig. 2B**). These findings suggested that deletion of the CAP region and truncation of the SH3 domain in BCR::ABL1 e6a3 could similarly relieve autoinhibition, favor kinase activation, and contribute to resistance to type II ABL1 inhibitors.

To investigate the structural consequences of deleting the exon 2–encoded regulatory region, we performed molecular modeling using AlphaFold 3. In native ABL1, the N-terminal CAP region and SH3 domain contribute to kinase autoinhibition through intramolecular interactions that constrain the relative positioning of the SH2 and kinase domains^2,10-13^. We hypothesized that loss of these regulatory elements in BCR::ABL1 e6a3 would disrupt the autoinhibited architecture and favor an active conformation in which the SH2 domain docks onto the kinase N-lobe. Consistent with this hypothesis, AlphaFold 3 predicted an active-like SH2–kinase arrangement across all five models (**Supplementary Fig. 2C–F**). The models exhibited high interface predicted template modeling (ipTM) scores of 0.92–0.93 and predicted template modeling (pTM) scores of 0.66–0.71 (**Supplementary Fig. 2C**). Residue-level confidence analysis further supported the predicted structural arrangement, with a mean predicted local distance difference test (pLDDT) score of 87.2, a median score of 93.4, and 89% of residues exceeding a pLDDT score of 70 (**Supplementary Fig. 2D**).

Further structural analysis revealed an extensive hydrophobic interface between the SH2 domain and kinase N-lobe (**Supplementary Fig. 2E–H**). At this interface, SH2 residue I145 inserts into a hydrophobic pocket formed by kinase residues M244, Y257, V268, A269, V270, and Y312, while Y215 packs above I145, potentially reinforcing the SH2–kinase interaction (Supplementary Fig. 2G,H). Notably, this hydrophobic pocket lies adjacent to the gatekeeper residue T315 and is connected through I313 to the regulatory hydrophobic spine (R-spine), a conserved structural network assembled in the active kinase conformation^2,3^. This arrangement suggests that SH2 docking onto the kinase N-lobe could reinforce the hydrophobic interactions to stabilize the active state. Consistent with the functional importance of this network, resistance-associated mutations that favor stabilization of the active conformation have been reported within these regulatory regions^2,3^. Conversely, disruption of the hydrophobic network by p.I313A, p.M290G, or p.L301G substitutions markedly impairs kinase activity^3^. Together, these findings support a structural mechanism in which deletion of the exon 2–encoded CAP region and truncation of the SH3 domain relieve N-terminal autoinhibition, allowing the SH2 domain to engage the kinase N-lobe and reinforce the hydrophobic network associated with kinase activation. Thus, BCR::ABL1 e6a3 is predicted to favor an active kinase conformation, providing a mechanistic explanation for enhanced kinase signaling and a potential structural basis for altered sensitivity to ABL1 inhibitors.

**SH2 docking at the kinase C-lobe disrupts a hydrophobic girdle supporting the regulatory and catalytic spines**

The SH2 domain regulates ABL1 kinase activity through distinct interactions with the kinase N- and C-lobes, favoring activation and autoinhibition, respectively. However, how these alternative docking arrangements regulate catalytic activity remains poorly understood. Our structural model predicts that SH2 residue I145 inserts into a hydrophobic pocket above the gatekeeper residue T315, potentially stabilizing the regulatory spine (R-spine) and catalytic spine (C-spine) in the active conformation (**Supplementary Fig. 10A,B**). Further structural analysis identified a previously unrecognized hydrophobic network extending through the kinase C-lobe and connecting the two spines, which we term the *hydrophobic girdle* (**Supplementary Fig. 10A–C**). This network comprises two hydrophobic arms extending through the C-lobe: one supporting the regulatory spine (F359, M351, I360, I418, V422, F425, L471, M472, C475, I488, and F486) and the other supporting the catalytic spine (V338, V339, L341, H375, and V379). Both arms converge at F493, M496, and F497 near the myristoyl-binding pocket. Notably, several residues within this network harbor mutations identified in imatinib-resistant patients and in our previous resistance screens and in patients (p.V338G, p.V339A/G, p.M351T/I, p.F359C, p.I360F, p.V379A, p.M472I and p.F486S)^2,3,8^, implicating their role in modulating this hydrophobic network in regulating enzymatic activity and drug resistance (**Supplementary Fig. 10A-B**). In the active state, when SH2 is disengaged from the C-lobe and myristate is absent, F497 and F493 bridge the two arms of the girdle (**Supplementary Fig. 10 B–C**). By contrast, SH2 docking at the C-lobe, or myristate occupancy in the adjacent pocket, induces an ~180° reorientation of M496 that displaces F497 and severs this connection, splitting the girdle into two disengaged arms and likely destabilizing the entire hydrophobic ensemble including both spines (**Supplementary Fig. 10 D–F**). These structural changes suggest that SH2 docking at the C-lobe likely destabilizes this interconnected hydrophobic network, including the R- and C-spines, thereby stabilizing the autoinhibited state. To test this model, we introduced glycine substitutions to disrupt hydrophobic packing and bulky hydrophobic substitutions (tryptophan at F493 and F497; phenylalanine at M496) to alter packing within the girdle in both native BCR::ABL1^p210^ and BCR::ABL1^e6a3^. We then assessed ABL1 autophosphorylation and total tyrosine phosphorylation (**Supplementary Fig. 10 G,H**). Substitution of F493 with either glycine or tryptophan markedly reduced kinase phosphorylation, suggesting that both loss of hydrophobic packing and increased steric bulk disrupt girdle integrity. As expected, p.F497W and p.M496F substantially increased phosphorylation, whereas, unexpectedly, p.F497G and p.M496G also produced modest increases in autophosphorylation (**Supplementary Fig. 10 G,H**). These findings demonstrate that bulky hydrophobic substitutions at M496 and F497 stabilize hydrophobic connectivity within the girdle, favoring the active kinase conformation, whereas glycine substitutions at these positions weekly activate the kinase through a distinct mechanism likely by destabilizing the autoinhibited conformation, highlighting the critical role of these residues in maintaining kinase autoinhibition. The reduced activity of the F493W/F497W double mutant likely reflects steric constraints imposed by bulky tryptophan residues, which may force the two arms of the hydrophobic girdle apart, weakening their assembly and connectivity with the R- and C-spines (**Supplementary Fig. 10 G, H**). Strikingly, simultaneous substitution of F493, M496, and F497 with either bulky hydrophobic residues (F493W/M496F/F497W) or glycine (F493G/M496G/F497G) nearly abolished kinase phosphorylation. Similar effects were observed in the BCR::ABL1 e6a3 background, indicating that the functional importance of these residues is preserved despite deletion of the exon 2–encoded regulatory region (**Supplementary Fig. 10 G,H**). Together, these findings support a critical role for the hydrophobic girdle in maintaining ABL1 structural integrity and catalytic activity by connecting the kinase C-lobe to the N-lobe through the R- and C-spines, thereby coordinating the hydrophobic interactions required for kinase catalysis.

Protein kinase activity is regulated by two conserved intramolecular hydrophobic networks that dynamically assemble to form a **“*hydrophobic switch*”^14-16^.** We previously characterized the regulatory spine (R-spine), a hallmark of active kinases that plays a critical role in substrate recognition, catalysis, and drug resistance^3,15,17^. Subsequently, a second network, the catalytic spine (C-spine), was identified as a key structural component of regulating catalysis and drug resistance^17^. While assembly of the R-spine defines the active kinase conformation, completion of the C-spine supports ATP binding and catalysis. Our structural and mutational analyses now identify a third hydrophobic network in the kinase C-lobe, termed the “*hydrophobic girdle”*, that connects these two spines and provides a potential mechanism by which SH2 docking regulates kinase activity. In this model, SH2 docking at the C-lobe disrupts girdle connectivity and destabilizes the active hydrophobic network, favoring autoinhibition, whereas SH2 docking at the N-lobe reinforces the R- and C-spines and promotes kinase activation by stabilizing the R and C spine. Thus, the SH2 domain appears to serve a dual regulatory function, maintaining autoinhibition through C-lobe docking while promoting activation through N-lobe docking.

This model provides a structural framework for understanding how myristate and asciminib stabilize the autoinhibited conformation and how activating mutations in the N-lobe hydrophobic pocket (M244, Y257, Y312, I313), the gatekeeper region, and the hydrophobic girdle (M496, F497) may transmit allosteric signals to stabilize the active state. It also offers a mechanistic explanation for the enhanced kinase activity and inhibitor resistance associated with BCR::ABL1 e6a3, in which disruption of the N-terminal regulatory architecture may favor SH2 repositioning toward the kinase N-lobe. Because asciminib promotes the inactive kinase conformation, mutations that disrupt SH2 docking at the C-lobe or weaken its coupling to the hydrophobic girdle may compromise allosteric inhibition. This mechanism could explain the pronounced resistance to asciminib monotherapy observed among variants carrying mutations in the SH3–SH2 and SH2–kinase linkers, which may perturb the intramolecular interactions required to maintain the autoinhibited state. Collectively, these findings extend the established R- and C-spine framework by identifying the hydrophobic girdle as a potential structural link between long-range allosteric regulation, kinase activation, and resistance to type-II and allosteric STAMP inhibitors.

**AlphaFold 3 modeling identifies a potential role for the BCR-derived DBL and PH domains in regulating BCR::ABL1 kinase autoinhibition**

Our resistance screening identified multiple mutations within the BCR-derived regulatory regions, particularly the DBL and pleckstrin homology (PH) domains and sequences encoded by exons 13 and 14. The emergence of resistance-associated mutations in these regions, despite their location outside the ABL1 kinase domain, raised the possibility that BCR-derived sequences contribute to kinase regulation through previously unrecognized intramolecular interactions. In native ABL1, kinase autoinhibition is maintained by interactions involving the N-terminal CAP, SH3, and SH2 domains. In contrast, BCR::ABL1 p210 retains a truncated ABL1 CAP region and contains an extensive BCR-derived N terminus comprising a coiled-coil oligomerization domain, an intrinsically disordered region, and the DBL and PH domains (**Fig. 4B**). These BCR-derived domains are connected to the ABL1 regulatory and kinase domains through sequences encoded by BCR exons 13 and 14. The coiled-coil domain is known to promote BCR::ABL1 oligomerization and kinase activation; however, the contributions of the DBL and PH domains to the regulation of ABL1 autoinhibition has not been reported. **We therefore reasoned that resistance-associated mutations in these BCR-derived regions might disrupt intramolecular contacts that constrain ABL1 kinase activity.** To investigate this possibility and establish a structural framework for interpreting the resistance mutations, we performed AlphaFold 3 modeling of BCR::ABL1 p210 to determine whether the DBL and PH domains interact with the ABL1 regulatory and catalytic domains.

Across five independent models, AlphaFold 3 predicted a broadly similar arrangement of the folded domains, despite the presence of an extensive intrinsically disordered region within the BCR-derived N terminus (**Supplementary Fig. 11A–D**). The predicted template modeling (pTM) scores ranged from 0.42 to 0.45, with model-ranking scores of 0.61–0.65 (**Supplementary Fig. 11A**). Residue-level confidence analysis revealed a mean predicted local distance difference test (pLDDT) score of 64.9 for the complete protein, reflecting the contribution of extended, poorly structured regions. In contrast, the eight folded domains exhibited a substantially higher mean pLDDT of 86.8, supporting confidence in their predicted local structures (**Supplementary Fig. 11B**). The predicted structure revealed a potentially important regulatory arrangement in which the BCR-derived DBL and PH domains form intramolecular interactions with SH3, SH2, and kinase domains of ABL1 (**Fig. 4C–F**). The model recapitulated the expected domain architecture, with residues 2–76 forming the previously characterized coiled-coil α-helix, residues 77–497 comprising an intrinsically disordered region, and the DBL (498–691) and PH (708–861) domains adopting well-folded conformations (**Supplementary Fig. 11A–D**). The exon 13–encoded region (residues 869–902) formed an α-helix, whereas the exon 14–encoded sequence adopted an unstructured loop. Within this assembly, the DBL domain packed against the kinase N-lobe, potentially displacing SH2 from its activating interface, while the PH domain interacted with SH2 and positioned it near the kinase C-lobe. At the PH–SH2 interface, SH2 residue I145 was nestled between residues D851, Y852 and E856 (PH domain), while PH residues Q864 and K867 were positioned to form additional interactions with ABL1 Q333. The exon 13–encoded helix was packed between the PH, SH3–SH2, and kinase domains, potentially reinforcing the compact multidomain assembly suggesting that mutations in exon13 and 14 encoded region would destabilize the BCR regulated autoinhibition. Together, these predicted interactions suggest that the DBL domain limits activating SH2 docking onto the kinase N-lobe, whereas the PH domain and exon 13–encoded helix stabilize SH2 docking at C-lobe to stabilize the autoinhibition.

Notably, mapping resistance-associated mutations onto the predicted structure revealed pronounced clustering at the DBL–kinase N-lobe, PH–SH2, and PH–exon 13 interfaces (**Fig. 4G–J**). At the PH–SH2 interface, resistance-associated substitutions included PH p.Y852G/S and SH2 p.I145R, located within the interaction network involving PH residues E856 and E859 (**Supplementary Fig. 11E**). This distribution suggests that mutations affecting either side of the PH–SH2 interface could weaken the interactions that maintain SH2 in its predicted inhibitory position. A second cluster was identified at the DBL–kinase interface, where DBL substitutions p.K662E and nearby residues H658 and N689 were positioned adjacent to kinase-domain substitutions p.K245E, p.H246R, p.K247E, and p.E275K (**Supplementary Fig. 11F**). The proximity of these residues suggests that resistance-associated mutations in either the DBL domain or kinase N-lobe may perturb the predicted interface, potentially allowing SH2 to adopt its activating configuration. Consistent with this model, several resistance-associated variants exhibited increased ABL1 autophosphorylation and downstream tyrosine phosphorylation (**Fig. 4K**), supporting a functional relationship between mutations in these regulatory regions and enhanced kinase activity. Collectively, these findings support a model in which the BCR-derived DBL and PH domains, together with the exon 13–encoded helix, establish an additional layer of intramolecular regulation that favors ABL1 autoinhibition. Disruption of these predicted interfaces by resistance-associated mutations may relieve these inhibitory constraints, promote SH2 docking onto the kinase N-lobe, and shift the conformational equilibrium toward the active kinase state. This mechanism provides a potential structural explanation for BCR::ABL1 inhibitor resistance arising from mutations outside the canonical inhibitor-binding sites.

**Supplementary Figure legends:**

**Supplementary Figure 1. Molecular characterization of the BCR::ABL1^e6a3^ translocation.**

**A.** Schematic of the e6a3 fusion junction, in which BCR exon 6 is joined in frame to ABL1 exon 3, with the deduced amino acid sequence across the breakpoint (Archer Analysis, IDT). **B.** Molecular monitoring: quantitative RT-PCR for BCR::ABL1 e13a2 (Asuragen; log reduction [MR] and IS%) and targeted RNA sequencing (Oncomine and Anchored Multiplex PCR; reads supporting e13a2 and e6a3). IS, International Scale; NA, not available. C. IGH clonality electropherograms (VH_FR1-JH and VH_FR2-JH; Invivoscribe BIOMED-2) showing the same IGH rearrangement at day 0 (e13a2 fusion) and day 263 (almost exclusively e6a3 fusion). **D.** SNP array at day 263: arr[GRCh37] 9q34.12(133,630,370_133,731,186)x1, 22q11.23(23,613,964_23,654,064)x1. Red arrows (DELETION) mark single-copy losses of 101.0 kb at ABL1 and 40.0 kb at BCR. The 22q loss extends ~22 kb beyond the e13a2 breakpoint, which the e6a3 deletion does not explain. **E-F.** IGV views at nucleotide resolution of the e13a2 breakpoints in BCR (chr22:23,632,470) and ABL1 (chr9:133,635,734). (G–H) IGV views at nucleotide resolution of the e6a3 breakpoints in BCR intron 6 (chr22:23,614,372) and ABL1 intron 2 (chr9:133,729,794).

**Supplementary Figure 2. BCR::ABL1^e6a3^ encodes a hyperactive kinase with altered SH2–kinase regulatory interactions. A.** Structural representation of ABL1 showing the positions of imatinib-resistant mutations identified within the exon 2–encoded CAP and SH3 regulatory regions. The SH3, SH2, and kinase domains are shown in cyan, green, and tan, respectively. Mutated residues are highlighted as spheres. **B.** Representative immunoblot analysis of ABL1 autophosphorylation in HEK293T cells expressing wild-type ABL1 or the indicated exon 2–encoded CAP and SH3 mutants. Phosphorylated ABL1 (pABL), total ABL1, and ACTIN are shown. The corresponding bar graph shows the pABL/ABL ratio normalized to wild-type ABL1, demonstrating increased autophosphorylation in several resistance-associated variants. **C.** Confidence metrics for the AlphaFold 3 model of BCR::ABL1^e6a3^. Predicted aligned error (PAE) matrices for five AlphaFold 3 models of the truncated ABL1 regulatory and kinase regions corresponding to BCR::ABL1 e6a3, plotted on a common 0–31.75 Å scale. Darker colors indicate lower predicted error in the relative positioning of residue pairs. Interface predicted template modeling (ipTM) and predicted template modeling (pTM) scores are indicated above each matrix. Thin lines distinguish protein residues from the ATP and Mg²⁺ tokens included in the modeling. **D.** Per-residue predicted local distance difference test (pLDDT) scores for the five AlphaFold 3 models, plotted according to ABL1 isoform 1a residue numbering. The top-ranked model (model 0) is shown in black, and the remaining four models are shown in gray. The domain architecture is indicated above the plot. Background shading denotes standard AlphaFold confidence ranges: very high (pLDDT >90), confident (70–90), low (50–70), and very low (<50). The dashed line indicates a pLDDT score of 70. The top-ranked model had a mean pLDDT of 87.2, a median of 93.4, and 89% of residues with scores above 70. **E–F.** Molecular surface (E) and ribbon (F) representations of the AlphaFold 3–predicted SH2–kinase arrangement in BCR::ABL1 e6a3. The SH2 domain docks against the kinase N-lobe, adopting an arrangement consistent with the active kinase conformation. The SH2, truncated SH3, and kinase domains are shown in green, cyan, and tan, respectively. **G–H.** Enlarged structural views of the hydrophobic interface connecting the SH2 domain to the kinase N-lobe and regulatory hydrophobic spine. SH2 residue I145 inserts into a hydrophobic pocket formed by kinase residues including M244, Y257, V268, A269, V270, and Y312, while Y215 packs above I145. The pocket is positioned near I313 and the gatekeeper residue T315, providing a potential structural connection between SH2 docking and the regulatory spine. Selected residues and resistance-associated substitutions are labeled.

**I.** Quantification of total tyrosine phosphorylation normalized to ACTIN (pY/ACTIN) in whole-cell lysates of HEK293T cells expressing the indicated BCR::ABL1 variants. Values are expressed relative to the unmodified BCR::ABL1 reference construct, indicated by the dotted line.

**J.** Quantification of phosphorylated BCR::ABL1 normalized to total ABL1 (pABL/ABL) in the indicated BCR::ABL1 variants, corresponding to the immunoblots shown in the main figure. Values are expressed relative to unmodified BCR::ABL1, indicated by the dotted line. Increased phosphorylation in selected variants is consistent with enhanced kinase activation.

**Supplementary Figure 3. Dose–response profiles of BCR::ABL1^e6a3^ and its gatekeeper variants across type II and type I inhibitors, alone and in combination with asciminib or ponatinib.** BaF3 cells expressing native BCR::ABL1 (BA), BA^e6a3^, BA^T315I^, BA^e6a3/T315I^, BA^T315M^ and BA^e6a3/T315M^, together with parental BaF3 cells, were treated with the indicated inhibitors for 72 h, and viability was measured and expressed as percent survival relative to vehicle-treated cells of the same line. Points are mean ± SD of three independent experiments, each performed in triplicate; curves are four-parameter nonlinear regressions and the IC_50_ values derived from them are listed beside each panel. In panels with a single concentration axis both agents were titrated at a fixed 1:1 ratio and one IC_50_ is reported; in panels with two concentration rows each agent was titrated over its own range, and where those ranges differ the IC_50_ is reported separately for each drug. Throughout, a variant is scored as resistant to a given inhibitor when its IC_50_ is significantly greater than that of native BCR::ABL1 (BA) measured in parallel. **A.** Ponatinib. **B.** Asciminib. **C.** Asciminib combined with ponatinib; the two agents were titrated over different ranges, and IC_50_ values are given for each. **D.** Imatinib. **E.** Nilotinib. **F.** Nilotinib combined with asciminib at a 1:1 ratio. **G.** Rebastinib (DCC-2036). **H.** Rebastinib combined with asciminib at a 1:1 ratio. **I.** Dasatinib. **J.** Asciminib combined with dasatinib, both titrated from 1 to 5,000 nM. **K.** Dasatinib combined with ponatinib, titrated over different ranges, with IC_50_ values given for each. **L.** Bosutinib. **M.** Asciminib combined with bosutinib, both titrated from 1 to 5,000 nM. **N.** Bosutinib combined with ponatinib, titrated over different ranges, with IC_50_ values given for each. BCR::ABL1^e6a3^ conferred resistance to the type II inhibitors imatinib, nilotinib, ponatinib and rebastinib and marked resistance to asciminib, while exhibiting hypersensitivity relative to type I inhibitors dasatinib and bosutinib compared to native BCR::ABL1. The gatekeeper variants conferred resistance across both inhibitor classes, and the compound e6a3/T315I and e6a3/T315M variants were the least sensitive in every condition tested, including the asciminib plus ponatinib combination in panel C.

**Supplementary Figure 4. BCR::ABL1^e6a3/T315I^ confers resistance to type I gatekeeper-selective ABL inhibitors.** Dose-response curves showing the viability of Ba/F3 cells expressing the indicated BCR::ABL1 variants after treatment with increasing concentrations of XL228, **A**; XL228 plus asciminib, **B**; VX-680, **C**; and VX-680 plus asciminib, **D**. IC_50_ values (nM) are listed beside each panel. Data are presented as mean ± S.D. (n = 3) from three independent experiments.

**Supplementary Figure 5. Axitinib binds wild-type ABL1 in the SRC-like inactive conformation and the p.T315I mutant in the DFG-in conformation.** **A.** Ribbon representation of the wild-type ABL1 kinase domain bound to axitinib (PDB: 4WA9). Axitinib and the residues of the regulatory spine are shown as cyan sticks and the activation loop in gold. **B.** Structure of the ABL1^T315I^ kinase domain bound to axitinib (PDB: 4TWP), with axitinib and the regulatory spine residues shown as pink sticks and the activation loop in gold. **C.** Overlay of the two axitinib-bound structures. The only substantial difference lies in the DFG motif. In the wild-type structure the DFG motif adopts the DFG-out conformation, in which the aspartate swings away from the active site and the phenylalanine takes its place; this breaks the regulatory spine while the activation loop remains extended and open, as in the active state, defining the SRC-like inactive conformation that axitinib appears to target in wild-type ABL1. In contrast, the p.T315I mutant retains the DFG-in conformation, keeping the regulatory spine intact and favoring productive axitinib binding. **D–F.** Close-up views of the ABL1 active site showing the contacts made by axitinib with wild-type ABL1, **D**; ABL1^T315I^, **E**; and the two structures overlaid, **F**. Note the change in the position of Phe382 between the wild-type (cyan) and p.T315I (pink) structures.

**Supplementary Figure 6. Axitinib in combination with ATP-site inhibitors.** Dose response curve showing the IC50 for each mutants against combination of axitinib. **A.** Axitinib with nilotinib. **B.** Axitinib with rebastinib (DCC-2036). **C.** Axitinib with XL228. **D.** Axitinib with dasatinib. **E.** Axitinib with bosutinib. **F.** Axitinib with VX-680. Combinations of axitinib with a type II inhibitor (A, B) or a type I inhibitor (D, E) inhibited native BCR::ABL1 and the single gatekeeper variants at low nanomolar concentrations but lost potency against the compound e6a3/T315I and e6a3/T315M variants, with IC_50_ values of 150.1 and 366.7 nM for axitinib plus nilotinib and 468.7 and 622.4 nM for axitinib plus bosutinib. Combinations with the Aurora kinase inhibitors XL228 (C) and VX-680 (F) suppressed all variants at similar concentrations, but inhibited parental BaF3 cells to the same extent (IC_50_ 23.6 and 11.56 nM, respectively), indicating loss of selectivity rather than on-target activity against BCR::ABL1.

**Supplementary Figure 7. The combination of axitinib with ponatinib and asciminib overcomes the resistance conferred by BCR::ABL1^e6a3/T315I^.** Immunoblots of total phosphotyrosine in whole cell extracts of BaF3 cells expressing the indicated BCR::ABL1 variants treated with ponatinib, asciminib, and axitinib alone or in combination. The triple combination of ponatinib, asciminib, and axitinib potently suppressed BCR::ABL1-driven total phosphotyrosine across all variants. Actin is shown as the loading control in the bottom panel. Representative data from two independent experiments.

**Supplementary Figure 8. Expression of BCR::ABL1^e6a3^ induces CD19 expression.** Percentage of CD19-positive cells over 3 weeks of in vitro culture of CD34⁺ cells transduced with the indicated BCR::ABL1 variants. BCR::ABL1^p190^ and BCR::ABL1^e6a3^ variants produced a significant increase in the proportion of CD19-positive cells. Representative data from two independent experiments presented as mean ± S.D. (n = 3); *p < 0.05, **p < 0.01, ***p < 0.001, and n.s. = not significant.

**Supplementary Figure 9. Strategy for detection of IGH V(D)J recombination.** **A.** Organization of the human IGH locus on chromosome 14q32.33 (not to scale), showing the V_H_, D_H_, and J_H_ segments and the constant region genes, together with the rearranged productive V–D–J allele, the spliced IGH mRNA, and the encoded immunoglobulin heavy chain. **B.** Germline IGHV gene structure, indicating the positions of the FR3VH1–7 forward primers and the JH consensus reverse primer. **C.** Position of the same primers on the rearranged V–D–J allele. **D.** Sequences, targets, and binding locations of the seven FR3 forward primers and the JH consensus reverse primer. **E.** Expected amplicon from a rearranged IGH allele, spanning FR3 through the D and J segments, with a predicted product size of ~150–300 bp depending on V, D, and J usage and junctional diversity.

**Supplementary Figure 10. A hydrophobic girdle supports both the regulatory and catalytic spines during the active state. A.** Ribbon representation of the active ABL1 core showing the SH3 (cyan) and SH2 (pale green) domains docked onto the kinase domain (white). Residues of the regulatory spine (R-spine, red), catalytic spine (C-spine, green), and the hydrophobic girdle (teal) are shown as surfaces. The girdle forms a contiguous hydrophobic connectivity that extends across the C-lobe and abuts the base of both spines. **B.** Isolated surface of the three networks with all constituent residues labeled. R-spine residues are red, C-spine residues green, and girdle residues teal. The gatekeeper T315 (red) sits at the junction of the R- and C-spines, while F493, M496, and F497 (labeled in red, brown, and green) mark the bottom of the girdle adjacent to the myristoyl pocket. Residues recovered as substitutions in the saturation mutagenesis screens are annotated with the observed amino acid change (for example p.L301F, p.F359C, p.I360F, p.M472I, p.F486S). **C.** Close-up of the girdle apex. F493 (red) is wedged between the two hydrophobic lobes, with M496 (brown) and F497 (green) completing the clamp that seals the pocket floor. **D.** The same model rotated 90°, with myristate (spheres) occupying the myristoyl pocket. The hydrophobic girdle (teal) packs directly against the bound acyl chain. **E.** Isolated view of the myristate–girdle interface. The myristoyl chain extends along the hydrophobic groove at the interface between the two girdle lobes. Myristate binding at c-lobe breaks two arms of girdle, suggesting that an intact girdle interface is required to stabilize the active state conformation. **F.** Girdle apex viewed from the myristoyl pocket, showing F493, M496, and F497 lining the pocket entrance. **G.** Immunoblots of total cell extracts expressing BA and the indicated single and compound girdle mutants, probed with anti-phosphotyrosine (anti-pY), anti-phospho-ABL (anti-pABL), and anti-ABL. Quantification of total phosphotyrosine and p-ABL, normalized to total ABL and expressed relative to BCR::ABL1, is shown below each blot. p.F497W, p.F497G, p.M496F, and p.M496G increased global tyrosine phosphorylation and ABL1 autophosphorylation, whereas every substitution at F493, including p.F493W, reduced both, as did the F493G/F497G and F493W/F497W double mutants. The triple mutants BA^F493W/M496F/F497W^ and BA^F493G/M496G/F497G^ abolished kinase activity despite preserved protein expression. M496 and F497 thus appear to be critical for maintaining kinase autoinhibition, as substitutions at either position with glycine or bulkier hydrophobic residues destabilize the autoinhibited state. Glycine substitutions at M496 and F497 produced modest kinase activation, whereas the bulkier hydrophobic substitutions M496F and F497W strongly activated the kinase, likely by strengthening hydrophobic connectivity within the girdle. These findings suggest that M496 and F497 play critical roles in stabilizing the autoinhibited conformation. In contrast, glycine substitution at F493 removes the hydrophobic packing that holds the two girdle lobes together, whereas tryptophan introduces steric bulk that forces them apart. Neither substitution is compatible with a catalytically competent kinase, identifying F493 as the structural anchor of the girdle (**Supplementary Fig. 10C–H**). **H.** The identical mutant panel in the BA^e6a3^ background reproduces the same rank order, with p.F497W and p.M496F highest, p.F493W and p.F493G lowest, and both triple mutants inactive, showing that the girdle controls catalytic output independently of the N-terminal autoinhibitory module lost in e6a3.

**Supplementary Figure 11. AlphaFold 3 model of full-length BCR::ABL1. A.** Predicted aligned error (PAE) matrices for five AlphaFold 3 models of full-length BCR::ABL1 p210, plotted on a common 0–31.75 Å scale. Darker colors indicate lower predicted error in the relative positioning of residue pairs. Predicted template modeling (pTM) and model-ranking scores are indicated above each matrix. **B.** Per-residue predicted local distance difference test (pLDDT) scores for the five AlphaFold 3 models. The top-ranked model (model 0) is shown in black, and the remaining four models are shown in gray. The domain architecture is indicated above the plot, including the BCR-derived coiled-coil, intrinsically disordered region, DBL and PH domains, exon 13–14 linker, and ABL1 regulatory and kinase domains. The top-ranked model had a mean pLDDT of 64.9 across the full-length protein and 86.8 across the eight folded domains. Background shading marks the standard AlphaFold confidence bands (very high, pLDDT > 90; confident, 70–90; low, 50–70; very low, < 50) and the dashed line marks pLDDT = 70. **C–D.** Ribbon representations of the predicted full-length BCR::ABL1 p210 structure shown in two orientations separated by a 180° rotation. The BCR-derived DBL domain (blue) packs against the upper surface of the ABL1 kinase N-lobe (tan), potentially preventing SH2 docking at its activating interface. The PH domain (pink) extends along the lateral surface of the kinase and engages the SH2 domain (green), positioning it near the kinase C-lobe. The SH3 domain is shown in cyan, the coiled-coil domain in gray, and intrinsically disordered regions as extended loops. Together, these interactions suggest that the DBL and PH domains form a compact multidomain assembly that favors ABL1 autoinhibition. **E.** Enlarged surface representation of the predicted PH–SH2 interface showing how the PH domain engages the SH2 domain through hydrophobic packing involving SH2 residue I145 and PH residues surrounding Y852, E856, and E859. Resistance-associated substitutions p.Y852G/S and p.I145R are highlighted at the interface. The clustering of these mutations suggests that disruption of PH–SH2 interactions may destabilize SH2 positioning near the kinase C-lobe and relieve autoinhibition. **F.** Enlarged surface representation of the predicted DBL–kinase N-lobe interface showing the DBL domain positioned directly above the kinase N-lobe and its αC-helix. Resistance-associated substitutions p.K662E in the DBL domain and p.K245E, p.H246R, p.K247E, and p.E275K in the kinase domain are highlighted, together with neighboring DBL residues H658 and N689. The clustering of resistance mutations on opposing surfaces of the DBL–kinase interface suggests that these substitutions may disrupt DBL-mediated inhibition of SH2 docking onto the kinase N-lobe, thereby favoring kinase activation and drug resistance.

**Interpretation of the confidence metrics.** AlphaFold 3 provides two complementary measures of structural confidence: the predicted local distance difference test (pLDDT), which evaluates confidence in local residue geometry, and predicted aligned error (PAE), which estimates uncertainty in the relative positioning of residues and domains. Generally, pLDDT values above 70 and PAE values below approximately 10 Å indicate relatively high confidence in local structural predictions and interdomain positioning, respectively. Structural modeling was performed using both full-length BCR::ABL1 (residues 1–2031) and a C-terminally truncated construct (residues 1–1521). Because both constructs yielded comparable structural predictions for the BCR region, we present the truncated model to exclude the poorly resolved, low-confidence C-terminal region without compromising the structural features of interest. The truncated models exhibited moderate overall confidence (pTM, 0.42–0.45; mean pLDDT, 64.6–65.3), with no steric clashes detected. These global scores largely reflect the extensive intrinsically disordered regions, which comprise approximately 37–40% of the protein. In particular, the BCR region spanning residues 77-497 and the ABL1 C-terminal region spanning residues 1396–1521 account for 551 of the 1,521 residues and exhibit low mean pLDDT values of 31.3 and 41.7, respectively. In contrast, the structured domains were predicted with high confidence, with a combined mean pLDDT of 86.8 and 93% of residues scoring above 70. Individual domain scores were similarly high for the BCR coiled-coil (81.3), DBL (84.3), and PH (85.5) domains and the ABL1 SH3 (88.9), SH2 (91.9), and kinase (87.2) domains. Low intradomain PAE values for SH2 (2.2 Å), DBL (4.1 Å), kinase (4.2 Å), and PH (5.4 Å) further support the predicted domain structures. Importantly, the ABL1 SH3–SH2–kinase autoinhibitory arrangement was highly conserved across all five models, with interdomain PAE values of 5.0–7.3 Å and Cα RMSD values of 0.3–0.9 Å following kinase-domain alignment. The BCR PH domain also formed a reproducible interface with ABL1 SH2 in four of five models, involving BCR residues D851, Y852, A855, E856, and E859 and ABL1 residues I145, N146, R166, and Y215. Notably, recurrent resistance-associated substitutions at D851 and Y852 (p.Y852G/S/D/C/N) in the patient cohorts (Supplementary Table 19) provide genetic support for the functional significance of this predicted interaction. Although the DBL–kinase interdomain PAE was higher (23–28 Å), resistance-associated mutations mapped to the proposed DBL–kinase N-lobe interface, including 24 mutated DBL residues positioned within 10 Å of the kinase N-lobe in the selected model. This clustering is consistent with a functionally important regulatory surface and supports the proposed contribution of the BCR DBL domain to kinase autoinhibition. Collectively, the structural predictions and resistance-associated mutation patterns support the model presented in **Figure 4**, in which the BCR PH and DBL domains participate in intramolecular interactions that regulate ABL1 autoinhibition. Future structural studies will help validate and refine the proposed model, providing further insights into the interdomain interfaces and conformational organization of full-length BCR::ABL1.

**Supplementary Figure 12. BCR-derived resistance mutations reduce sensitivity to asciminib-based combinations.** **A–L.** Dose-response curves showing the viability of BaF3 cells expressing BA, BA^T315I^, and the indicated BCR exon 13–14 point mutants and linker deletion mutants. For each inhibitor, the single agent is shown in the native background (asciminib, **A**; nilotinib, **D**; bosutinib, **G**; dasatinib, **J**), the asciminib combination in the native background (asciminib plus ponatinib, **B**; asciminib plus nilotinib, **E**; asciminib plus bosutinib, **H**; asciminib plus dasatinib, **K**), and the asciminib combination in the p.T315I background (**C**, **F**, **I**, **L**). Data are presented as mean ± S.D. (n = 3) from three independent experiments. **M, N.** IC_50_ values (nM) for every variant and drug combination in the BCR::ABL1, **M**, and BCR::ABL1^T315I^, **N**, backgrounds.

**Supplementary Figure 13. Detection of the e1a2 transcript in patients with TKI-resistant CML.** Agarose gel of RT-PCR products amplified from CML_1, CML_2, CML_3, CML_14, CML_15, CML_16, and CML_17, using primers BCR26FP3 and ABLSH226RP1 (2132 bp) together with a no-template control and a 1-kb molecular weight marker (MWM). As expected, the two patients with B-ALL carrying p190 (CML_3 and CML_15) gave the e1a2 product of approximately 700 bp, whereas the e13a2 and e14a2 transcripts amplified expected product 2132 bp (CML_1, CML_2, CML_14, and CML_17). These data confirm that e1a2 is the major transcript in CML_3 and CML_15 samples. Both patients also expressed e13a2 at low level, which under asciminib treatment appears to drive emergence of e6a3 transcript (Figure 4L).

**Supplementary Figure 14. Axitinib and bosutinib occupy overlapping sites and act in combination against BCR::ABL1^e6a3^ variants.** **A, B.** Surface and stick representations of the ABL1 active site bound to axitinib, **A**, and bosutinib, **B**, with T315, L301, M290, F381, and H361 labeled. **C.** Overlay of the two ligands (axitinib, red; bosutinib, blue) showing that they occupy the same pocket. **D.** Dose-response curves showing the viability of BaF3 cells expressing the indicated BCR::ABL1 variants treated with bosutinib plus axitinib; IC_50_ values (nM) are listed beside the panel. **E.** Colony-forming unit assay of CD34⁺ cells expressing the indicated BCR::ABL1 variants treated with bosutinib alone or bosutinib plus axitinib, expressed as the percentage of colonies relative to untreated cells. Data are presented as mean ± S.D. (n = 3); *p < 0.05, **p < 0.01, ***p < 0.001, and n.s. = not significant.
